# KINGS-OWL: a browser-native suite for RNA-seq analysis and biological interpretation enabled by the lightweight sequence-mapping algorithm CHUMA

**DOI:** 10.64898/2026.12.11.773238

**Authors:** Daisuke Tsugama, Kota Kambara, Sintho Wahyuning Ardie

## Abstract

Next-generation sequencing (NGS) data can generate biologically important discoveries, but their analysis remains inaccessible to many researchers because most tools are implemented as command-line applications. Although browser applications have improved accessibility, practical browser-native NGS analysis has been limited by computational requirements of existing mapping algorithms. Here, we developed the Character-level Hash-Utilizing Mapping Algorithm (CHUMA), a lightweight sequence-mapping algorithm based on flat hash-table indexing and *k*-mer offset voting. CHUMA was implemented as CHO-MVC for short-read mapping and variant calling and as CHOMP for homolog identification. Using WebAssembly, we further developed MCHO-OWL for RNA-seq mapping and GOATER-OWL for functional term enrichment analysis, and integrated them with the previously developed DEAR-OWL (for differential gene expression analysis) and MEAM-OWL (for motif enrichment analysis) applications into KINGS-OWL, a browser-native suite for NGS analysis. MCHO-OWL completed RNA sequencing (RNA-seq) analyses of both Arabidopsis and pearl millet datasets within practical execution times in a standard web browser. Differential expression analyses derived from CHO-MVC showed greater concordance with STAR than those derived from kallisto in the tested Arabidopsis dataset. Combining MCHO-OWL, DEAR-OWL, MEAM-OWL, and GOATER-OWL successfully reproduced previously reported biologically meaningful findings, including correlations between specific promoter motif abundance and gene expression levels, as well as enrichment of biologically relevant Gene Ontology (GO) terms. These results demonstrate that browser-native applications can support practical RNA-seq analysis from read mapping to biological interpretation. KINGS-OWL provides an accessible framework for NGS analysis, while CHUMA offers a lightweight mapping strategy that can facilitate additional browser-native bioinformatics applications.

## Introduction

Large-scale genomic and genetic sequence data derived from next-generation sequencing (NGS) facilitates the discovery of novel and significant findings, but the analysis of such data is not universally accessible. This is because NGS data analysis tools are predominantly implemented using command-line interfaces (CLI). Web browser applications hold implementation value because they can provide a graphical user interface (GUI) independent of the operating system, leading Galaxy to develop a browser application for NGS data analysis (Galaxy Community, 2022). However, this architecture is server-driven, involving data reception by a server, processing via CLI tools, and result return, which can lead to prolonged queuing times until analysis completion and introduce risks of data leakage. With the development of systems such as WebAssembly (Wasm) (Rossberg, 2019), it has become relatively easier to create server-independent browser applications based on existing CLI tools. For instance, DESeq2 (implemented in R and C++) for the differential expression analysis (DEA) and differentially expressed gene (DEG) identification of gene expression in RNA sequencing (RNA-seq) (Love et al., 2014) was ported to a browser application (DEAR-OWL) via Wasm and WebR (Stagg and Lionel, 2023, for WebR; Kambara et al., 2026, for DEAR-OWL). Enrichment analysis of sequence motifs in DEG promoters involves relatively low computational complexity, leading to the development of a browser application (MEAM-OWL) that performs such analysis using the native browser language JavaScript (Jin et al., 2026). Nevertheless, concerning NGS read mapping, the amount of data to be analyzed is substantial, and the algorithms of existing tools are not simple; consequently, no browser application has been developed capable of completing the analysis at a practical speed under the resource constraints specific to the browser.

In this study, motivated by the implementation of such browser applications, we focused on the fact that hash lookups are the fastest and lightest operations in computer processing, and by utilizing this with a simple structure (a flat hash table index), we devised an algorithm (Character-level Hash-Utilizing Mapping Algorithm: CHUMA) for high-speed and resource-efficient sequence mapping. Algorithms leveraging the speed of hash lookups have already been adopted in fast RNA-seq read mappers such as kallisto (Bray et al., 2016) and Salmon (Patro et al., 2017), and in fast large-scale protein sequence comparison tools such as MMseqs2 (Steinegger and Söding, 2017); however, the index structure and query processing method of CHUMA are simpler than those of these tools, enabling functionality across various computer environments and resources. We utilized this to develop MCHO-OWL (Mapping Console with Hash Orchestration on the Web (Lite)), a browser application for RNA-seq read mapping and subsequent variant calling. In addition, we also developed GOATER-OWL (GO & Any Term Enrichment Analysis Resource on the Web (Lite)), a browser application that, given an arbitrary set of protein sequences as a query, comprehensively identifies orthologs in a model organism on the fly, associates them with terms such as Gene Ontology (GO) (Gene Ontology Consortium, 2023), and analyzes their enrichment in DEGs. With these two applications, along with the aforementioned DEAR-OWL and MEAM-OWL, it became possible to complete a series of NGS data analyses, from mapping to enrichment analysis, using server-independent browser applications. These tools contribute to increasing the accessibility of NGS data and thereby promoting new discoveries.

## Materials and Methods

Implementation and testing of CHO-MVC, CHOMP, and GPU-accelerated version of CHO-MVC (CHO-MVG), as well as implementation of MCHO-OWL, GOATER-OWL and KINGS-OWL (Kaleidoscopically Integrated NGS Suite on the Web (Lite)), are described in Supplementary Methods. The core CHUMA-based mapping logic for these tools is illustrated in Figure 1A.

**Figure 1.**
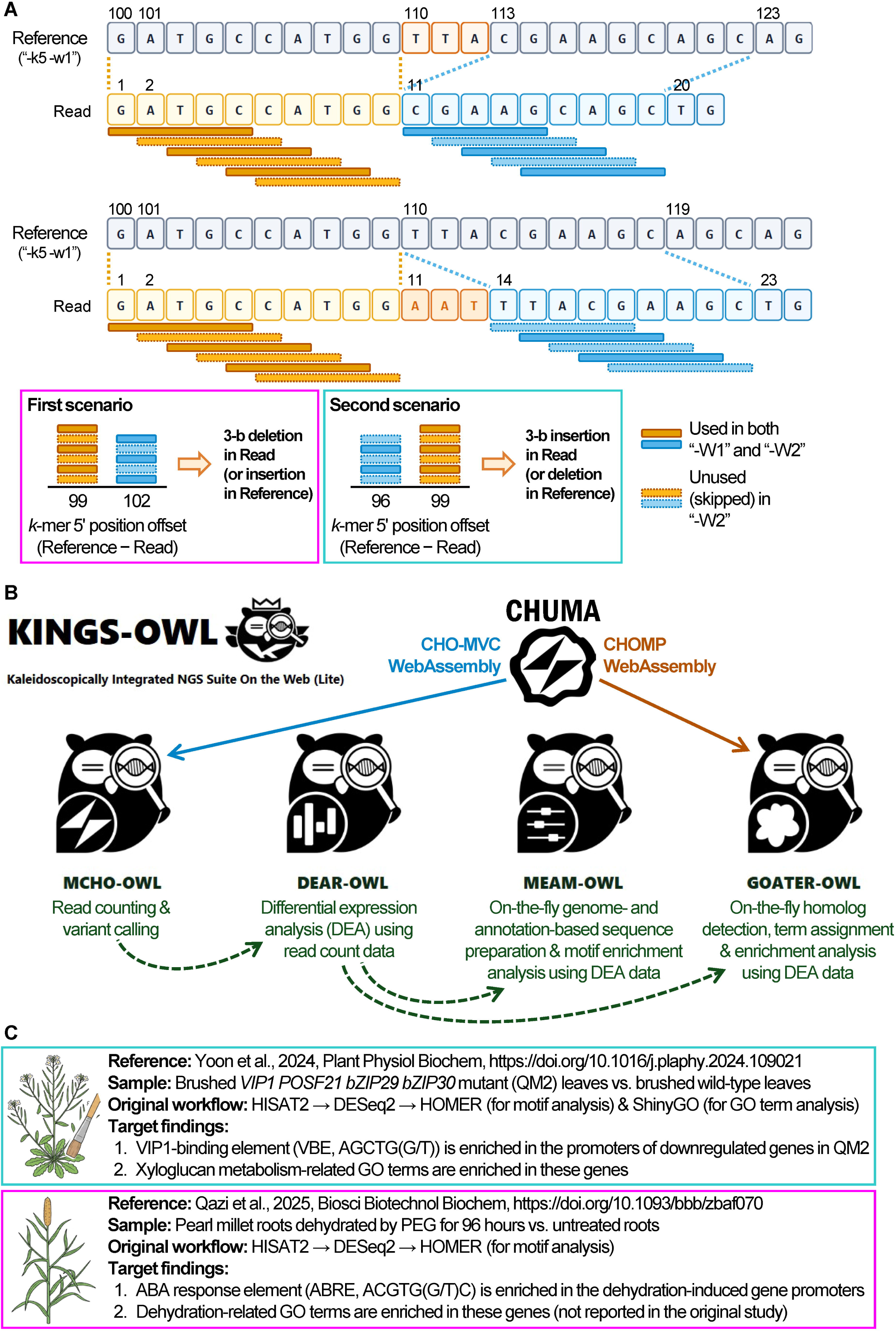
CHUMA-based implementation of KINGS-OWL and its workflow. (A) CHUMA-based implementation of CHO-MVC for mapping NGS-derived short reads and calling sequence variants. Read mapping and variant calling are performed using “mountains” formed by *k*-mer 5′-position offsets (Reference - Read). The illustrated example uses the “-k5 -w1” setting, which specifies a *k*-mer length of 5 and a reference-index stride of 1 (maximum density), together with either “-W1” or “-W2”, which specify read-hash lookup strides of 1 and 2, respectively. (B) Architecture and workflow of KINGS-OWL. The CHO-MVC engine in MCHO-OWL and the CHOMP engine used for on-the-fly homolog identification and term assignment in GOATER-OWL were implemented in WebAssembly. (C) Public datasets and biologically meaningful findings used to evaluate the KINGS-OWL workflow.

### Testing the KINGS-OWL workflow

KINGS-OWL chains four client-side browser applications via standard file formats: MCHO-OWL (Step 1: read mapping, quantification, and variant calling), DEAR-OWL (Step 2: differential expression analysis), MEAM-OWL (Step 3A: promoter motif enrichment), and GOATER-OWL (Step 3B: ortholog assignment and functional term enrichment) (Figure 1B and C). All browser-based tests were executed primarily in Microsoft Edge on the same workstation described above (AMD Ryzen 5 7640HS, 25 GiB RAM).

### Datasets and browser mapping benchmarks on MCHO-OWL

Two publicly available plant RNA-seq datasets were analyzed as uncompressed single-end FASTQ inputs without prior read trimming (as exact *k*-mer offset voting in CHO-MVC does not require pre-trimming):

1. ***Arabidopsis thaliana* (model plant):** Eleven single-end FASTQ files (“SQM21_1.clean.fq” through “SWT3_2.clean.fq”, except “SWT1_2.clean.fq”, approximately 1.5-Gb nucleotides per file; unpaired R1 and R2 derivatives from SRA accessions “SRR22251989”, “SRR22251998”, “SRR22251997”, “SRR22251990”, “SRR22251991”, and “SRR22251992”, derived from brushed leaves of wild-type (“SWT”) and *VIP1 POSF21 bZIP29 bZIP30* quadruple knockout mutant (“SQM2”) plants; Yoon et al., 2024) were mapped against the *Arabidopsis* TAIR10 cDNA reference (“Arabidopsis_thaliana.TAIR10.cdna.all.fa”, Ensembl Plants release 63 (Yates et al., 2026)). Reference indices (“.chk” for CHO-MVC and “.idx” for kallisto) were pre-built locally inside MCHO-OWL prior to mapping. Each file was processed individually in MCHO-OWL using the CHO-MVC engine (corresponding to the “-k20” option in the CLI version) with variant calling enabled (“-v”) at “-W5” (setting the read has lookup step/stride size as 5), and in mapping/quantification-only mode (without “-v”) at “-W 5”, “-W 10”, “-W 20”, and “-W 30”, as well as using the kallisto engine (“kallisto-web”) in single-end mode with 1 thread (“-t 1”) and 5 threads (“-t 5”), using default parameters for the other options.
2. **Pearl millet (non-model plant):** Twelve single-end FASTQ files (“CK_R96h_1_1.fastq” through “D_R96h_3_2.fastq”, 3–5-Gb nucleotides per file; unpaired R1 and R2 derivatives from “SRR16071973”–“SRR16071968”, comparing control (“CK_R96h”) and polyethylene glycol (PEG)-stressed (“D_R96h”) roots at 96 h; Ji et al., 2021) were mapped against pearl millet transcript sequences (“Pg_transcript_seqs.fa”, retrieved from TGIF-DB (Varshney et al., 2017; Tsugama and Takano, 2021)) using reference indices pre-built in MCHO-OWL. All 12 files were processed in batch mode within MCHO-OWL using the CHO-MVC engine (“-k 20 -W 20”, quantification only) and the kallisto engine (default single-end parameters) to evaluate total batch execution times on large non-model datasets.

### Differential expression analysis via DEAR-OWL

Per-sample read count tables generated by MCHO-OWL (from both the CHO-MVC and kallisto engines) and, for *Arabidopsis*, by STAR (Dobin et al., 2013) (see Supplementary Methods for read count acquisition via STAR) were merged into sample-by-gene count matrices using “bjoin.html” (Tsugama, 2026); fractional “est_counts” values produced by the kallisto engine were rounded to the nearest integer prior to differential expression testing. Count matrices were uploaded to DEAR-OWL (Kambara et al., 2026) to compare “SQM” versus “SWT” (*Arabidopsis*) and “D_R96h” versus “CK_R96h” (pearl millet), defining differentially expressed genes (DEGs) at adjusted *p*-value (padj) < 0.05 and |log_2_ fold change| >= 1. Resulting DEG sets and fold-change estimates from the *Arabidopsis* dataset were compared across MCHO-OWL (CHO-MVC and kallisto) and STAR.

### Promoter motif-gene expression level correlation validation via MEAM-OWL

To verify that the upstream browser outputs integrate cleanly with downstream *cis*-regulatory analysis, promoter sequences defined as the 500-bp region upstream of the coding sequence (CDS) (extracted for *Arabidopsis* using the TAIR10 GFF3 annotation, and obtained as described in the MEAM-OWL study (Jin et al., 2026)) were evaluated together with DEAR-OWL expression outputs on MEAM-OWL using its Pearson correlation module, assessing concordance with motif–expression correlations reported in the MEAM-OWL study (Jin et al., 2026).

### Ortholog assignment and GO term enrichment validation via GOATER-OWL

To evaluate functional annotation and enrichment in GOATER-OWL, protein sequences were first subjected to on-the-fly CHOMP ortholog mapping and Gene Ontology (GO) term association inside the browser:

● For *Arabidopsis*, “Arabidopsis_thaliana.TAIR10.pep.all.fa” (Ensembl Plants release 63) was mapped against the pre-built *Arabidopsis* reference index (“-W 1”, minimum hit count >= 2) with a 50% minimum query coverage threshold.
● For pearl millet, “Pg_protein_seqs.fa” (retrieved from TGIF-DB) was mapped against the pre-built rice reference index (“-W 1”, minimum hit count >= 2) with a 0% minimum query coverage threshold, and “_protein” suffixes were stripped from query identifiers to match transcript and gene identifiers in the DEAR-OWL matrices.

GO term enrichment was then tested across all three statistical modules implemented in GOATER-OWL Mode 1 (Hypergeometric / Fisher’s exact test) and Mode 2 (Mann-Whitney U test and DRIMust-like dynamic threshold rank test) with a Benjamini-Hochberg false discovery rate (FDR) (Benjamini and Hochberg 1995)-adjusted *p*-value cutoff of 0.05. For discrete Mode 1 over-representation testing, DEGs downregulated in the quadruple mutant (“SQM” vs. “SWT”) were evaluated for *Arabidopsis*, whereas DEGs upregulated under PEG-induced drought stress (“D_R96h” vs. “CK_R96h”) were evaluated for pearl millet. For continuous Mode 2 testing, complete log_2_ fold-change and differential expression matrices from DEAR-OWL were evaluated directly.

## Results

### Development of KINGS-OWL based on CHUMA

CHUMA was first implemented as CHO-MVC (CLI version, C++), an NGS-derived short-read mapper. Its logic constructs “peaks” of hits using offsets, maps reads to a reference based on the positions and heights of these peaks, and calls at most one single-nucleotide polymorphism, insertion, or deletion per read (Figure 1A). Relatively computationally intensive processes, such as seed extension, dynamic programming, and probability distribution-based mapping correction, are not performed at all.

CHO-MVC was benchmarked and parameterized using *Arabidopsis* RNA-seq data (Supplementary Figure S1). Compared with STAR-minipileup, CHO-MVC identified more large indels and detected a known AT1G43700 (*VIP1*) deletion mutation (Supplementary Figure S2; Supplementary Table S1). CHOMP was subsequently developed for rapid homolog identification based on the same CHUMA concept. Benchmarking and parameter optimization are summarized in Supplementary Figure S3.

Based on these results, we developed two web browser applications, MCHO-OWL and GOATER-OWL. MCHO-OWL is an NGS-derived short-read mapper that implements the CHO-MVC engine as well as the kallisto engine (kallisto-web) via Wasm (Supplementary Figure S4). GOATER-OWL implements three enrichment-analysis modules and a CHOMP-based homolog assignment engine, enabling on-the-fly functional annotation and enrichment analysis for non-model organisms (Supplementary Figure S5). By combining these with DEAR-OWL (Kambara et al., 2026) and MEAM-OWL (Jin et al., 2026), we completed KINGS-OWL, a suite of browser applications for NGS (Figure 1B). We then tested whether biologically important findings discovered in NGS data analyses of previous studies (Yoon et al., 2024; Qazi et al., 2025) could be obtained using KINGS-OWL (Figure 1C).

### KINGS-OWL can extract biologically important information

On *Arabidopsis* datasets, the CHO-MVC engine on MCHO-OWL became faster as the “-W” value increased and outperformed the kallisto engine at “-W10” or higher (Figure 2A). On pearl millet datasets, CHO-MVC also completed batch analysis faster than the kallisto engine (5774 s versus 7942 s for 12 samples; Figure 2B). These processing times indicate that browser-based RNA-seq analysis can be performed within practical timeframes.

**Figure 2.**
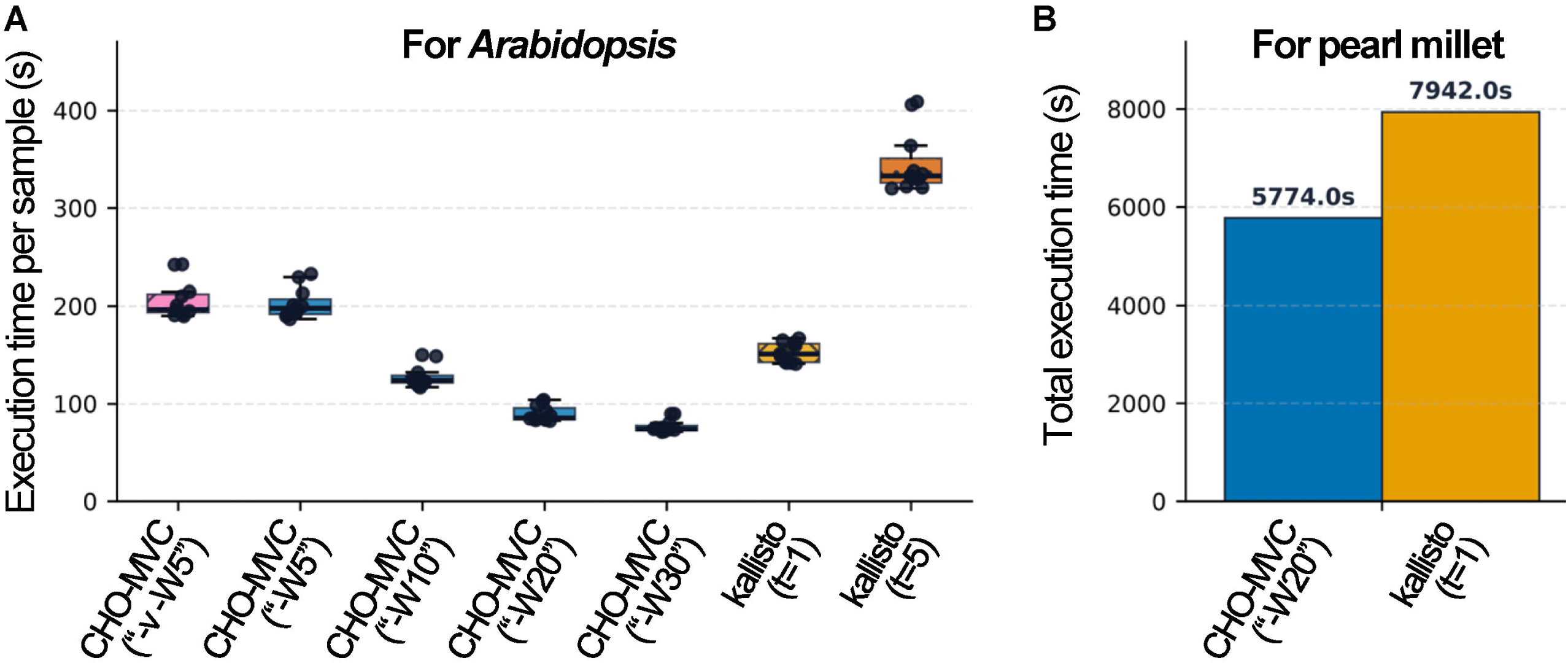
Execution times of MCHO-OWL analyses. (A) Per-sample execution times for 11 *Arabidopsis* single-end RNA-seq datasets analyzed with the indicated engines and parameter settings. Pre-built indices generated from all *Arabidopsis* cDNA sequences were used (“.chk” for CHO-MVC and “.idx” for kallisto). VC, mapping and variant calling; Map, read counting only. (B) Total execution times for batch analysis of 12 pearl millet single-end RNA-seq datasets using pre-built indices generated from all pearl millet cDNA sequences.

Using the read count data obtained from MCHO-OWL (the CHO-MVC and kallisto engines), DEA was performed with the DESeq2 engine of DEAR-OWL. For the *Arabidopsis* data, the same DEA was also performed using read count data obtained from the STAR-dependent CLI pipeline. Among the correlation coefficients between the datasets obtained by these methods, the correlation between STAR and CHO-MVC was higher than those between kallisto and CHO-MVC and between STAR and kallisto (Figure 3A). Consistently, the extent of overlap in differentially expressed genes (DEGs) was also greatest between STAR and CHO-MVC among the three pairwise combinations of tools (Figure 3B).

**Figure 3.**
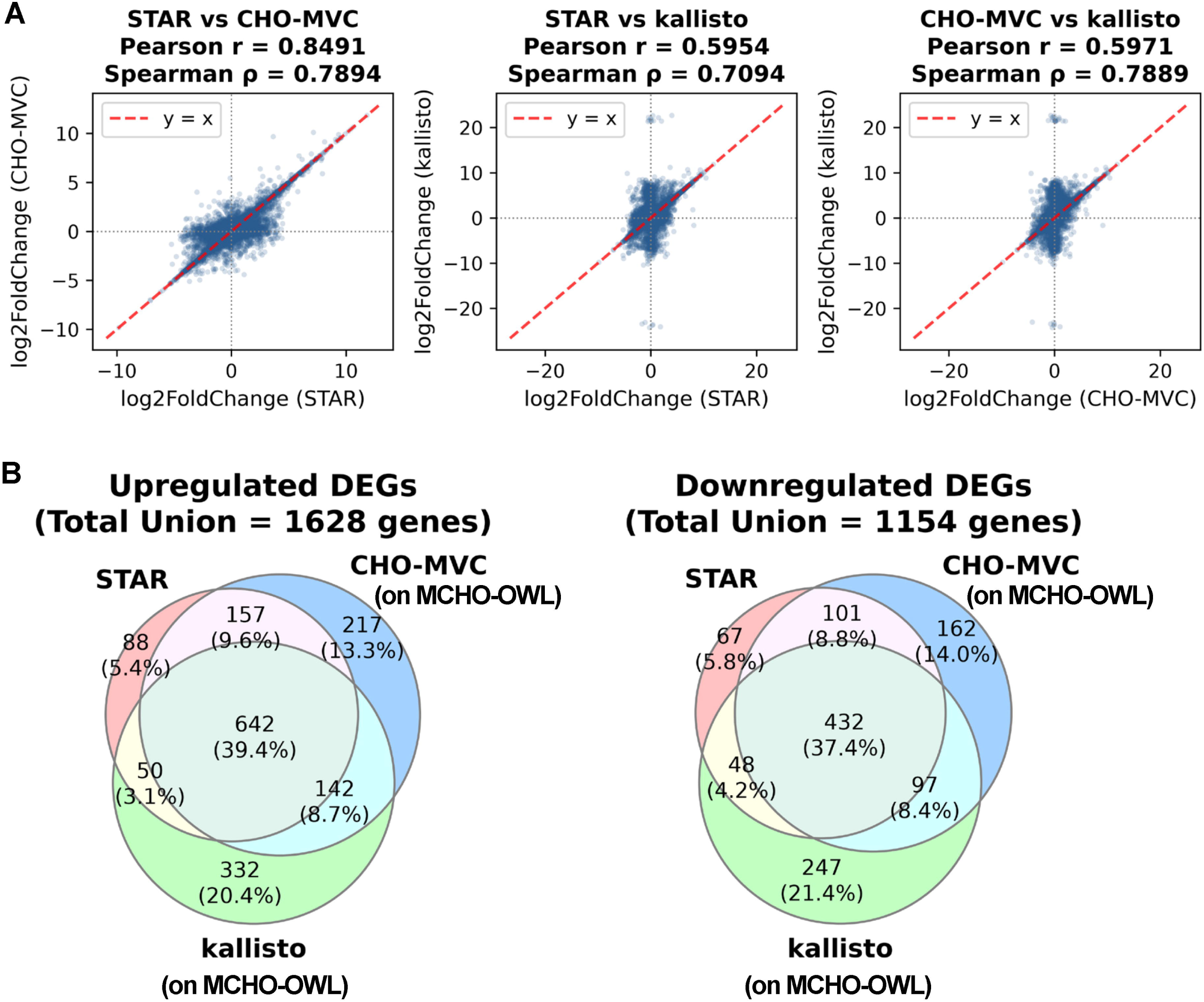
Comparison of differential expression analysis (DEA) results obtained using MCHO-OWL and STAR. (A) Scatter plots of differential expression levels (log_2_ fold change) and the corresponding correlation coefficients. Read-count data generated using the CHO-MVC (“-W20”) and kallisto (t = 1) engines in Figure 2A, together with STAR-derived counts (Supplementary Figure S1D), were analyzed using the DESeq2 engine in DEAR-OWL to compare brushed QM2 mutant (“SQM”) and brushed wild-type (“SWT”) leaf samples. Differential expression estimates for all genes were used for correlation analysis. **(B)** Venn diagrams showing overlap among differentially expressed genes (DEGs) identified using CHO-MVC, kallisto, and STAR. DEGs were derived from the DEA results shown in panel A.

For *Arabidopsis* data, MCHO-OWL- and DEAR-OWL-derived outputs reproduced the previously reported negative association between promoter VBE abundance and gene expression (Figure 1C, top panel; Figure 4A). For pearl millet data, positive associations between promoter ABRE abundance and dehydration-induced expression were detected (Figure 1C, bottom; Figure 4B). GOATER-OWL also identified target terms: xyloglucan-related terms from *Arabidopsis* data and dehydration-related terms from pearl millet data across its enrichment modules (Figure 5).

**Figure 4.**
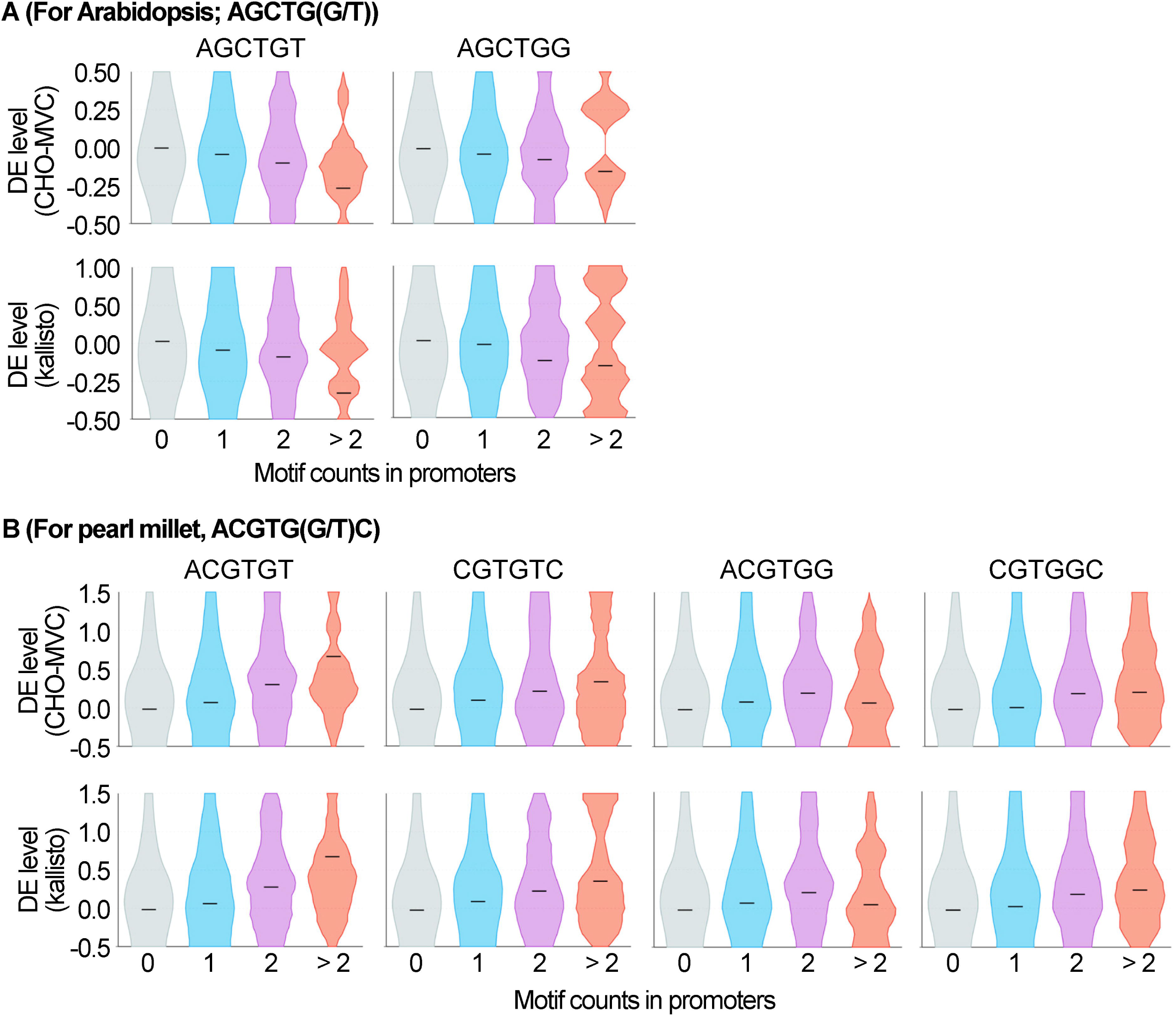
Detection of promoter motif-expression associations using MCHO-OWL-, DEAR-OWL-, and MEAM-OWL-derived data. (A) Detection of the negative association between promoter VBE abundance and differential expression (DE) levels in *Arabidopsis*. DE data generated in Figure 3A (CHO-MVC and kallisto) together with *Arabidopsis* promoter sequences (500-bp upstream regions from translation start sites) were analyzed using the Pearson module of MEAM-OWL with all 6-mers as candidate motifs. (B) Detection of the positive association between promoter ABRE abundance and DE levels in pearl millet. Read-count data generated by MCHO-OWL (CHO-MVC and kallisto) were analyzed using the DESeq2 module of DEAR-OWL to calculate DE levels between dehydrated and untreated roots. Resulting DE estimates and pearl millet promoter sequences (500-bp upstream regions from translation start sites) were analyzed using the Pearson module of MEAM-OWL with all 6-mers as candidate motifs. For both CHO-MVC- and kallisto-derived datasets, the association was stronger for ACGTGTC than for ACGTGGC, consistent with previous MEAM-OWL analyses based on HISAT2 (Kim et al., 2019)-derived data.

**Figure 5.**
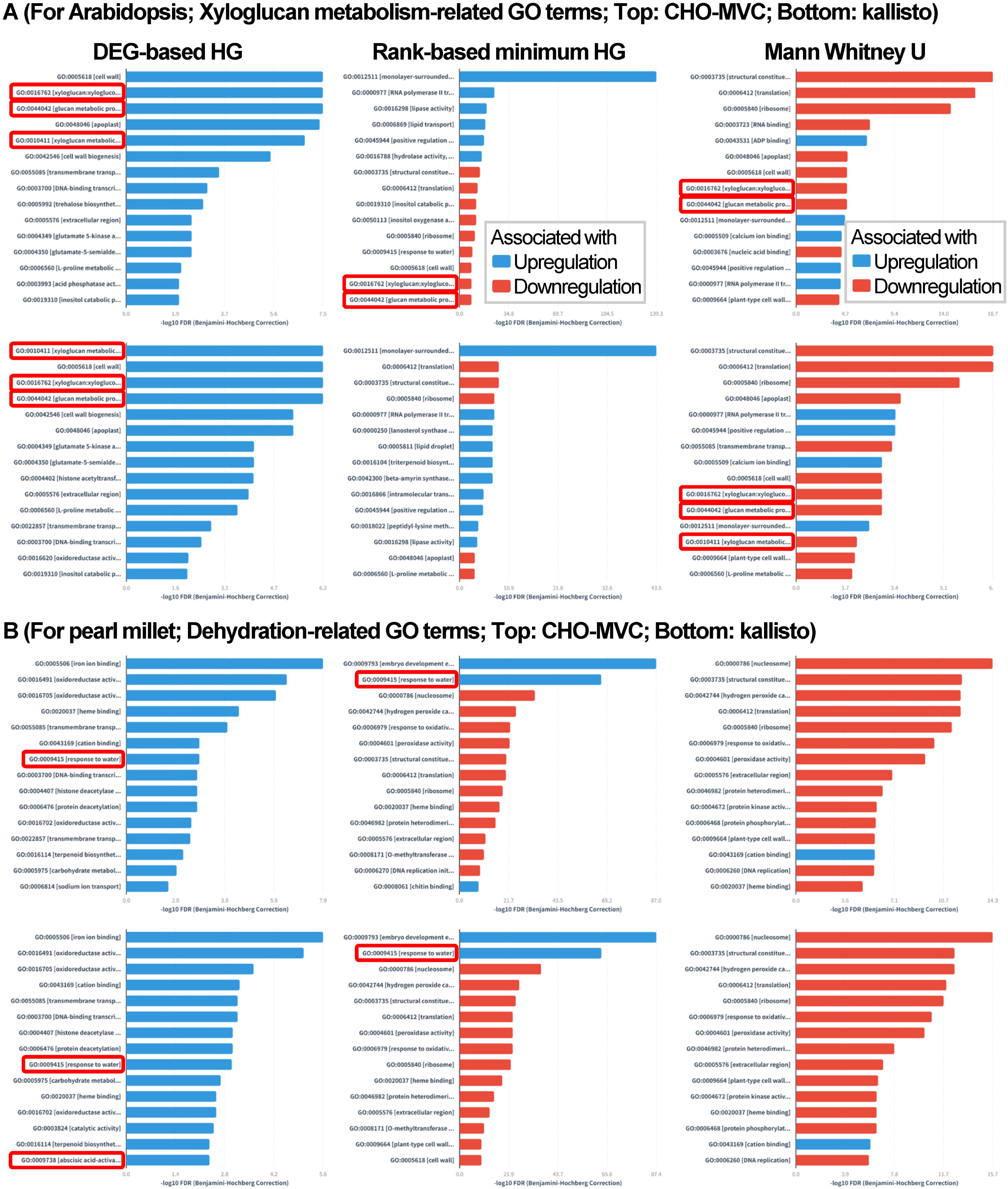
Detection of GO term enrichment using MCHO-OWL-, DEAR-OWL-, and GOATER-OWL-derived data. In each analysis engine and module, the 15 most significantly enriched GO terms are shown on the *x*-axis, and their significance levels are shown on the *y*-axis as −log_10_(FDR-adjusted *p*-values). Target GO terms are highlighted by rectangles. (A) Detection of xyloglucan-related GO terms in *Arabidopsis* data, including GO:0010411 (“xyloglucan metabolic process”), GO:0016762 (“xyloglucan:xyloglucosyl transferase activity”), and GO:0044042 (“glucan metabolic process”). The DEA results shown in Figure 3 (CHO-MVC and kallisto) were analyzed using the GOATER-OWL enrichment modules. (B) Detection of dehydration-related GO terms in pearl millet data, including GO:0009415 (“response to water”) and GO:0009738 (“abscisic acid-activated signaling pathway”). Read-count data generated by MCHO-OWL (CHO-MVC and kallisto) were analyzed using the DESeq2 module of DEAR-OWL, and the resulting expression and DEG data were analyzed using the GOATER-OWL enrichment modules.

## Discussion

In this study, KINGS-OWL was constructed, enabling the entire workflow from RNA-seq data processing to biological interpretation to be executed solely within a browser. KINGS-OWL successfully reproduced previously reported biological findings in publicly available datasets of *Arabidopsis* and pearl millet.

It should be noted that the CHO-MVC- or CHOMP-derived results can differ from those from existing mappers (such as STAR, kallisto, and DIAMOND), and also vary depending on the analysis options. Leveraging the specific “algorithm-specific features” of these tools and options can lead to new discoveries. For example, CHO-MVC detected a greater number of large indels from RNA-seq data than the STAR-minipileup pipeline (Supplementary Figure S2; Supplementary Table S1). Although these could be artifacts, it is also possible that they sensitively capture genuine patterns such as alternative splicing. Validating such possibilities in follow-up studies would be worthwhile.

In developing GOATER-OWL, in addition to “completing term enrichment analysis for non-model organisms within a single tool”, “promoting new discoveries and hypothesis generation” was prioritized. The former was achieved via CHOMP, while the latter was intended to be realized by enabling the execution of three modules, including a Mann-Whitney U module, which has rarely been implemented in a GUI. This design concept is also shared with MEAM-OWL (Jin et al., 2026). In the future, we plan to perform analyses using GOATER-OWL and MEAM-OWL with new experimental datasets to verify that concept.

A limitation of CHUMA (particularly CHO-MVC) is that its index tends to become large. While mapping whole-genome sequencing-derived short reads to whole-genome sequences for variant calling (genotyping-by-sequencing, GBS) is commonly performed, achieving sufficient sensitivity and accuracy in variant calling requires keeping the reference index step/stride size (the “-w” option) in CHO-MVC at approximately 5 or less, which is in a trade-off relationship with index file size and processing time. It should be noted that large index sizes easily conflict with browser-specific constraints (such as the ∼3 GB memory usage limit) and may also strain computer storage space. A reliable use case for MCHO-OWL is RNA-seq analysis using cDNA sequences rather than whole-genome sequences as a reference (which is also the default requirement for the pseudo-aligners kallisto and Salmon). Additional limitations of MCHO-OWL, albeit in favor of high speed, include the lack of support for downloading read data from public databases/repositories, processing compressed data (such as gzip), and processing paired-end data (for CHO-MVC only). Implementing these features without compromising speed will likely require novel algorithms or tools.

In conclusion, despite certain limitations, this study completed KINGS-OWL as a suite of browser applications capable of executing the major steps of RNA-seq analysis based on a novel mapping algorithm, CHUMA. The ability to process big data within a practical timeframe under browser constraints is largely attributable to the fast, lightweight, versatile, and scalable nature of CHUMA. Not limited to web browsers, CHUMA can expand the range of practical sequence-mapping applications under constrained computational environments.

## Acknowledgements

The authors acknowledge the computational resources provided by The University of Tokyo.

## Declaration on the use of generative AI

During manuscript preparation and software development, the authors used large language models (Gemini 1.5 Flash and Microsoft Copilot) to assist with manuscript drafting, source-code prototyping, documentation, and code refinement. All software designs, algorithmic concepts, analyses, and final manuscript contents were reviewed, validated, and approved by the authors, who take full responsibility for the work.

## Code availability

The latest source code for CHUMA, KINGS-OWL, MCHO-OWL and GOATER-OWL is available on GitHub at https://github.com/tsugama-eng/chuma, https://github.com/tsugama-eng/kings-owl, https://github.com/tsugama-eng/mcho-owl, and https://github.com/tsugama-eng/goater-owl, respectively.

## Data availability

The CHUMA and KINGS-OWL testing data generated in this study are available on Figshare (https://doi.org/10.6084/m9.figshare.35232193 and https://doi.org/10.6084/m9.figshare.35217766, respectively). The archived versions of the source code for CHUMA, KINGS-OWL, MCHO-OWL and GOATER-OWL are available on Zenodo at https://doi.org/10.5281/zenodo.25077702, https://doi.org/10.5281/zenodo.25078011, https://doi.org/10.5281/zenodo.25078048, and https://doi.org/10.5281/zenodo.25078127, respectively).

## Author contributions

D.T. conceived the study, developed CHUMA, CHO-MVC, CHOMP, MCHO-OWL, GOATER-OWL and KINGS-OWL, analyzed the data, and wrote the manuscript. K.K. implemented the kallisto-web engine and contributed to beta testing of the software. S.W.A. contributed to beta testing of the OWL applications and preparation of the initial manuscript draft. All authors reviewed and approved the final manuscript.

## References

Benjamini Y, Hochberg Y. Controlling the false discovery rate: a practical and powerful approach to multiple testing. J R Stat Soc B. 1995; 57: 289–300.

Bray NL, Pimentel H, Melsted P, Pachter L. Near-optimal probabilistic RNA-seq quantification. Nat Biotechnol. 2016; 34: 525–527. 10.1038/nbt.3519

Dobin A, Davis CA, Schlesinger F, Drenkow J, Zaleski C, Jha S, Batut P, Chaisson M, Gingeras TR. STAR: ultrafast universal RNA-seq aligner. Bioinformatics. 2013; 29: 15–21. 10.1093/bioinformatics/bts635

Galaxy Community. The Galaxy platform for accessible, reproducible and collaborative biomedical analyses: 2022 update. Nucleic Acids Res. 2022; 50: W345–W351.

Gene Ontology Consortium; Aleksander SA, Balhoff J, Carbon S, Cherry JM, Drabkin HJ, Ebert D, Feuermann M, Gaudet P, Harris NL, Hill DP, Lee R, Mi H, Moxon S, Mungall CJ, Muruganugan A, Mushayahama T, Sternberg PW, Thomas PD, Van Auken K, Ramsey J, Siegele DA, Chisholm RL, Fey P, Aspromonte MC, Nugnes MV, Quaglia F, Tosatto S, Giglio M, Nadendla S, Antonazzo G, Attrill H, Dos Santos G, Marygold S, Strelets V, Tabone CJ, Thurmond J, Zhou P, Ahmed SH, Asanitthong P, Luna Buitrago D, Erdol MN, Gage MC, Ali Kadhum M, Li KYC, Long M, Michalak A, Pesala A, Pritazahra A, Saverimuttu SCC, Su R, Thurlow KE, Lovering RC, Logie C, Oliferenko S, Blake J, Christie K, Corbani L, Dolan ME, Drabkin HJ, Hill DP, Ni L, Sitnikov D, Smith C, Cuzick A, Seager J, Cooper L, Elser J, Jaiswal P, Gupta P, Jaiswal P, Naithani S, Lera-Ramirez M, Rutherford K, Wood V, De Pons JL, Dwinell MR, Hayman GT, Kaldunski ML, Kwitek AE, Laulederkind SJF, Tutaj MA, Vedi M, Wang SJ, D’Eustachio P, Aimo L, Axelsen K, Bridge A, Hyka-Nouspikel N, Morgat A, Aleksander SA, Cherry JM, Engel SR, Karra K, Miyasato SR, Nash RS, Skrzypek MS, Weng S, Wong ED, Bakker E, Berardini TZ, Reiser L, Auchincloss A, Axelsen K, Argoud-Puy G, Blatter MC, Boutet E, Breuza L, Bridge A, Casals-Casas C, Coudert E, Estreicher A, Livia Famiglietti M, Feuermann M, Gos A, Gruaz-Gumowski N, Hulo C, Hyka-Nouspikel N, Jungo F, Le Mercier P, Lieberherr D, Masson P, Morgat A, Pedruzzi I, Pourcel L, Poux S, Rivoire C, Sundaram S, Bateman A, Bowler-Barnett E, Bye-A-Jee H, Denny P, Ignatchenko A, Ishtiaq R, Lock A, Lussi Y, Magrane M, Martin MJ, Orchard S, Raposo P, Speretta E, Tyagi N, Warner K, Zaru R, Diehl AD, Lee R, Chan J, Diamantakis S, Raciti D, Zarowiecki M, Fisher M, James-Zorn C, Ponferrada V, Zorn A, Ramachandran S, Ruzicka L, Westerfield M. The Gene Ontology knowledgebase in 2023. Genetics. 2023; 224: iyad031. 10.1093/genetics/iyad031

Ji Y, Lu X, Zhang H, Luo D, Zhang A, Sun M, Wu Q, Wang X, Huang L. Transcriptome reveals the dynamic response mechanism of pearl millet roots under drought stress. Genes (Basel). 2021; 12: 1988. 10.3390/genes12121988

Jin X, Kambara K, Ardie SW, Tsugama D. MEAM-OWL for browser-based analysis of motif enrichment and associations with gene expression. bioRxiv. 2026. 10.64898/2026.11.17.767221, 25 November 2026, preprint.

Kambara K, Ardie SW, Tsugama D. DEAR-OWL: a fully browser-based hybrid resource for instant or precise differential gene expression analysis. bioRxiv. 2026. 10.64898/2026.07.28.741369, 1 August 2026, preprint.

Kim D, Paggi JM, Park C, Bennett C, Salzberg SL. Graph-based genome alignment and genotyping with HISAT2 and HISAT-genotype. Nat Biotechnol. 2019; 37: 907–915. 10.1038/s41587-019-0201-4

Love MI, Huber W, Anders S. Moderated estimation of fold change and dispersion for RNA-seq data with DESeq2. Genome Biol. 2014; 15: 550. 10.1186/s13059-014-0550-8

Patro R, Duggal G, Love MI, Irizarry RA, Kingsford C. Salmon provides fast and bias-aware quantification of transcript expression. Nat Methods. 2017; 14: 417–419. 10.1038/nmeth.4197

Qazi M, Kambara K, Gupta SK, Takano T, Tsugama D. Evidence that abscisic acid mediates gene activation under dehydrating conditions in pearl millet. Biosci Biotechnol Biochem. 2025; 89: 1081–1091. 10.1093/bbb/zbaf070

Rossberg A (ed.). WebAssembly Core Specification. W3C. 2019. https://www.w3.org/TR/wasm-core-1/ (11 December 2026, date last accessed).

Stagg GW, Lionel H. webR: R compiled for WebAssembly. 2023. https://docs.r-wasm.org/webr/latest/ (11 December 2026, date last accessed).

Steinegger M, Söding J. MMseqs2 enables sensitive protein sequence searching for the analysis of massive data sets. Nat Biotechnol. 2017; 35: 1026–1028. 10.1038/nbt.3988

Tsugama D. Admin-utilities (v1.0.0). Zenodo. 2026. 10.5281/zenodo.25151952, 12 December 2026, software repository.

Tsugama D, Takano T. TGIF-DB: terse genomics interface for developing botany. BMC Res Notes. 2021; 14: 181. 10.1186/s13104-021-05599-4

Varshney RK, Shi C, Thudi M, Mariac C, Wallace J, Qi P, Zhang H, Zhao Y, Wang X, Rathore A, Srivastava RK, Chitikineni A, Fan G, Bajaj P, Punnuri S, Gupta SK, Wang H, Jiang Y, Couderc M, Katta MAVSK, Paudel DR, Mungra KD, Chen W, Harris-Shultz KR, Garg V, Desai N, Doddamani D, Kane NA, Conner JA, Ghatak A, Chaturvedi P, Subramaniam S, Yadav OP, Berthouly-Salazar C, Hamidou F, Wang J, Liang X, Clotault J, Upadhyaya HD, Cubry P, Rhoné B, Gueye MC, Sunkar R, Dupuy C, Sparvoli F, Cheng S, Mahala RS, Singh B, Yadav RS, Lyons E, Datta SK, Hash CT, Devos KM, Buckler E, Bennetzen JL, Paterson AH, Ozias-Akins P, Grando S, Wang J, Mohapatra T, Weckwerth W, Reif JC, Liu X, Vigouroux Y, Xu X. Pearl millet genome sequence provides a resource to improve agronomic traits in arid environments. Nat Biotechnol. 2017; 35: 969–976. 10.1038/nbt.3943

Yates AD, Austine-Orimoloye O, Azov AG, Barba M, Barnes I, Barrera-Enriquez VP, Becker A, Bennett R, Berry A, Bhai J, Bhurji SK, Branco Lins PR, Brooks L, Budhanuru Ramaraju S, Campbell LI, Carbajo Martinez M, Carpenter J, Charkhchi M, Cortes LA, Davidson C, Dickson S, Dodiya K, Donaldson S, El Houdaigui B, El Naboulsi T, Fairbrother-Browne A, Falola O, Fatima R, Gonzalez Martinez J, Gurbich T, Hall H, Hardy M, Hollis Z, Hunt T, Kay M, Kaikala V, Lazar A, Lemos D, Lodha D, Mathlouthi N, Merino GA, Merritt R, Mirabueno LP, Mushtaq A, Nakib Hossain S, Pérez-Silva JG, Piližota I, Poppleton D, Prosovetskaia I, Raj S, Salam AIA, Saraf S, Sinha S, Sipos B, Sitnik V, Suner MM, Surapaneni L, Tierney JAS, Urbina-Gómez D, Veidenberg A, Walsh TA, Allen JM, Alvarez-Jarreta J, Cheema J, Batista da Rocha J, De Silva NH, Tricomi FF, Giorgetti S, Ilsley GR, Keatley J, Loveland JE, Mudge JM, Naamati G, Tate J, Willhoft NL, Winterbottom A, Flint BR, Frankish A, Haggerty L, Hunt SE, Clark EL, Dyer SC, Freeberg MA, Martin FJ, Finn RD. Ensembl 2026. Nucleic Acids Res. 2026; 54: D1053–D1060. 10.1093/nar/gkaf1239

Yoon HS, Fujino K, Liu S, Takano T, Tsugama D. VIP1 and its close homologs confer mechanical stress tolerance in *Arabidopsis* leaves. Plant Physiol Biochem. 2024; 215: 109021. 10.1016/j.plaphy.2024.109021

