## Supplementary Figure for "KINGS-OWL: a browser-native suite for RNA-seq analysis and biological interpretation enabled by the lightweight sequence-mapping algorithm CHUMA"

[*]Corresponding author. E-mail: tsugama@g.ecc.u-tokyo.ac.jp; Tel: +81 80 7373 5307


This file includes:


- Supplementary Methods ................... 2-18
- References ........................................ 18-22
- Supplementary Figures ..................... 23-29

### Supplementary Methods

#### Implementation of CHO-MVC and CHOMP based on the CHUMA

CHUMA was implemented in C++ with OpenMP multithreading (chuma.cpp) and compiled using the GNU C++ compiler (g++ v15.2.0 on Ubuntu 26.04.1 LTS on Windows Subsystem for Linux 2 (WSL2)) with the -O3, -march=native, and -fopenmp optimization flags (Tsugama, 2026a). Specifically, the next-generation sequencing-derived short nucleotide sequence mapping, expression quantification, and variant-calling implementation of CHUMA is designated CHO-MVC, which serves both as the standalone CLI tool and as the CHUMA-based (non-Kallisto) mapping engine underlying MCHO-OWL. Its protein-sequence counterpart, which is designed for rapid homology searching using a reduced amino acid alphabet (-P option in chuma.cpp), is designated CHOMP. Both CHO-MVC and CHOMP operate in three execution modes: (i) on-the-fly index construction and query mapping, (ii) binary index compilation and export (-E), and (iii) query mapping against a pre-built binary index (-L).

**Sequence encoding and flat hash index construction:** In CHO-MVC (nucleotide mode), reference and query nucleotide bases (A, C, G, and T) are encoded into 2-bit integers (0, 1, 2, and 3, respectively; ambiguous bases such as N default to 0), allowing *k*-mers of up to 32 nucleotides (default k = 20, configurable via the -k option) to be packed into 64-bit unsigned integers (using rolling bit-shifts during reference indexing). Reverse-complement sequences are generated directly in this 2-bit representation using a bitwise XOR operation (base ^ 3).

In CHOMP (protein mode, activated via the -P option), standard 20-letter amino acid sequences are mapped onto the 10-letter Murphy reduced alphabet (Murphy et al., 2000: {L,V,I,M}, {C}, {A}, {G}, {S,T}, {P}, {F,Y,W}, {E,D,K,Q}, {R}, and {H,N}) and encoded in 4 bits per residue, enabling the packing of k-mers up to 16 residues (default $k = 9$) into a 64-bit integer. When a General Feature Format version 3 (GFF3) annotation file is supplied to CHO-MVC (-g), annotated gene features are extracted as primary reference targets, while unannotated genomic intervals are segmented into contiguous intergenic block targets to ensure comprehensive read mapping across the entire genome.

Reference *k*-mers are indexed in a custom open-addressing flat hash table (SuperFastFlatMap) with linear probing, where the bucket array capacity (num_buckets) is pre-allocated to 1.2 times the estimated number of sampled *k*-mers (or loaded unique *k*-mer buckets, corresponding to a maximum load factor of approximately 0.83 in the loaded index) and indexed using modulo arithmetic (% num_buckets). Each 64-bit k-mer key is hashed using a 64-bit integer mixing function (xorshift-multiply-xorshift with the constant 0xbf58476d1ce4e5b9) and mapped to buckets storing a vector of 8-byte MatchInfo entries (comprising a 32-bit target sequence ID and a 32-bit position offset per occurrence). Reference sampling density is controlled by a stride parameter (-w, default 1 for CHO-MVC and 3 for CHOMP), and highly repetitive *k*-mers can optionally be capped via a repeat-masking cutoff (-r, default 0, disabled). When exporting an index (-E), occupied hash buckets are sorted in ascending key order and serialized into a compact binary .chk file along with reference metadata and 2-bit or 4-bit encoded sequences. When loading a pre-built index (-L), all MatchInfo entries are unpacked contiguously into a single one-dimensional memory pool (global_match_pool) and referenced via direct pointers within SuperFastFlatMap to maximize CPU cache locality; furthermore, the loader automatically infers the indexed k-mer length and sampling stride (-w) directly from the binary payload size and stored sequence lengths.

**Query streaming, offset-voting mapping, and output generation:** Query reads or sequences in FASTQ or FASTA format (uncompressed or gzip-compressed, streamed via pigz or gzip pipes using a 1 MB stream buffer) are loaded in chunks (10,000 entries for <10 threads, scaled to 100,000, 300,000, and 600,000 entries for ≥10, ≥30, and ≥60 OpenMP threads, respectively, via the -t option; default uses all available threads) and processed in parallel. For each query, k-mers are sampled at a configurable scanning stride (-W, default 1) and queried against SuperFastFlatMap. In CHO-MVC, both forward and reverse-complement strands are evaluated unless strand-specific mode (-s) is enabled; in CHOMP (-P), only the forward query sequence is evaluated. For each *k*-mer hit at reference position pos and query position i, a candidate alignment offset (offset = pos - i) is recorded per target sequence. Target-wise offset histograms are tallied to identify the primary peak frequency (h1, at offset o1) and secondary peak frequency (h2, at offset o2). A single-end query is assigned to the target sequence and strand maximizing h1, requiring at least three k-mer hits (h1

>= 3) within valid reference sequence boundaries in CHO-MVC, or at least two hits (h1 >= 2) in CHOMP. In paired-end mode (-p), both mates (R1 and R2) are evaluated independently and retained as a mapped pair if at least one mate satisfies h1 >= 3, both map to the same target sequence, and they exhibit opposite strand orientations.

For CHO-MVC, raw read or pair counts and length-normalized transcripts per million (TPM) values are written per sample (*_counts.txt) and compiled across all samples into unified expression matrices (global_expression_counts_matrix.txt and global_expression_tpm_matrix.txt). For CHOMP (-P), candidate targets are scored by the sum of the top two offset peak frequencies (h1 + h2), and the top five hits per query—along with query and reference coverage percentages and aligned intervals—are reported in *_query_protein_top5.txt.

**Lightweight variant calling in CHO-MVC:** When variant calling is enabled in CHO-MVC (-v; disabled in CHOMP), mapped reads harboring a secondary offset peak (h2 >= 2 for single-end reads, or h2 >= 2 in both mates for paired-end reads) undergo base-level sequence comparison against the assigned reference target, whereas reads lacking a qualifying secondary peak are counted exclusively for expression quantification to avoid unnecessary base-level alignment overhead. Per-base read depth (DP) is accumulated across each target sequence (weighted as 1.0 per single-end read and 0.5 per mate in paired-end mode to account for paired-end coverage). Putative insertions or deletions (indels, up to 100 bp in length) are inferred from the offset jump between the primary and secondary peaks (|o1 - o2|) around the estimated breakpoint, and single-nucleotide polymorphisms (SNPs) are called outside a local mask around detected indels (spanning ±5 bp around deletion breakpoints or the inserted span plus 5 bp downstream for insertions). Candidate variants are aggregated in thread-local hash pools, filtered for minimum read depth (DP >= 5) and allele frequency (AF >= 0.05), and sorted by target name and 1-based genomic coordinate. Finally, to eliminate frameshift-induced false positives, SNPs occurring in dense clusters (more than two SNPs within a ±15-bp neighborhood of a candidate SNP) are filtered out prior to generating Variant Call Format version 4.2 (VCFv4.2) (Danecek et al., 2011; https://samtools.github.io/hts-specs/VCFv4.2.pdf) output (*_variants.vcf).

#### Implementation of GPU-accelerated version of CHO-MVC (CHO-MVG)

To exploit massively parallel hardware for high-throughput read mapping, a hybrid CPU–GPU implementation of the CHUMA algorithm, designated CHO-MVG (beta version), was developed using CUDA C++ in combination with OpenMP (chomvg.cpp, cuda_bridge.h, and cuda_kernels.cu) and compiled with the NVIDIA CUDA compiler driver (nvcc, CUDA Toolkit v12.4.131) using the -O3, -arch=sm_89, -Xcompiler -fopenmp, and -DUSE_CUDA flags.

**Host-to-device index flattening:** Reference sequences (with optional GFF3 carving via -g, sampling stride -w, and repeat masking via -r) are first parsed on the host into SuperFastFlatMap using the same 2-bit nucleotide (or 4-bit Murphy10 protein) encoding as CHO-MVC and CHOMP. Prior to read processing, flatten_and_upload_to_cuda() extracts all populated hash buckets, sorts them in ascending order of their 64-bit packed k-mer keys, and converts the index into a Compressed Sparse Row (CSR)-like flat layout (CudaFlatIndex) in GPU global memory (VRAM) comprising four contiguous device arrays: sorted unique keys (d_sorted_keys), per-key value offsets (d_value_offsets), occurrence counts (d_value_sizes), and flattened {gene_id, pos} pairs (d_flat_values). Replacing host-side open-addressing probes with binary search over d_sorted_keys eliminates hash-collision warp divergence across GPU threads.

**Pinned-memory streaming and dual CUDA streams:** Input FASTQ or FASTA files (uncompressed or gzip-compressed via pigz, gzip, or gunzip pipes) are read into 128 MB host text blocks and parsed zero-copy into record pointers (FastqRecordRef). Reads are processed in chunks of 250,000 records (using pre-allocated double-buffered page-locked host arrays via cudaMallocHost supporting up to 1,000,000 records and 400,000,000 flattened bases per buffer) paired with dual CUDA streams (stream0 and stream1). Within each chunk, OpenMP threads encode sequences (and reverse complements as separate device read entries unless -s or -P is active) into the active pinned host buffer, which is then transferred asynchronously to GPU memory via cudaMemcpyAsync alongside sequence offsets and lengths before launching kmer_mapping_vram_complete_kernel (256 threads per block).

**Two-pass GPU mapping kernel with early-exit optimization:** In kmer_mapping_vram_complete_kernel, each GPU thread processes one read (or strand entry) in up to two passes:

1. **Pass 1 (gene-level k-mer voting):** Query *k*-mers are sampled at stride -W (read_window_step) and matched against d_sorted_keys via binary search. Hit counts are tallied per candidate target in a per-thread register/local array (tracking up to 16 distinct targets per read), and the target with the highest hit count (max_hits >= 3) is selected. When neither variant calling (-v) nor protein mode (-P) is enabled, the kernel resolves ties across equally top-scoring targets (base_weight / tied_gene_count, where base_weight is 1.0 for single-end and 0.5 per mate for paired-end reads), atomically increments d_global_gene_counts via atomicAdd, and exits immediately without executing offset-resolution loops.

2. **Pass 2 (offset-peak resolution):** When -v or -P is enabled, the kernel re-scans the query *k*-mers for hits belonging to the winning target (best_pair_gene), calculates candidate alignment offsets (pos - w), and accumulates an offset histogram in a 128-entry local buffer to determine the primary peak (best_offset1, max_h1) and secondary peak (best_offset2, max_h2). These summary coordinates are written to DeviceAlignmentOutput in VRAM and returned to the host via download_cuda_alignment_outputs().

**Hybrid CPU post-processing for variant calling and expression matrices:** Following GPU *k*-mer lookup, host OpenMP threads perform fine-grained downstream processing from the returned DeviceAlignmentOutput structures. In nucleotide mode with -v, host threads accumulate per-base read depth, infer putative indels (<= 100 bp) from primary and secondary peak offset jumps, and scan base-level mismatches across aligned reads (discarding reads exhibiting 10 or more mismatches as alignment noise). Candidate variants are buffered to thread-local temporary files (*_tmp_vcall_t<tid>.txt), subsequently merged in parallel using OpenMP, filtered for minimum read depth (DP >= 5.0) and allele frequency (AF >= 0.05), stripped of dense SNP clusters (more than two SNPs within 15 bp), and exported in VCFv4.2 format (_variants.vcf). In protein mode (-P), host threads query the CPU SuperFastFlatMap to compile full top-5 target rankings and coverage metrics (_query_protein_top5.txt). Finally, GPU-accumulated gene counts are downloaded via download_cuda_depth_and_counts() to generate per-sample count and TPM files (*_counts.txt) and unified multi-sample expression matrices (global_expression_counts_matrix.txt and global_expression_tpm_matrix.txt).

#### Implementation of MCHO-OWL

MCHO-OWL is implemented as a dual-panel single-page web application ("index.html") integrating two independent WebAssembly (Wasm) (Rossberg, 2019) engines side by side: the CHO-MVC Engine (left panel) and the kallisto (Bray et al., 2016) Engine (right panel) (Tsugama, 2026b). All file parsing, indexing, mapping, quantification, and variant-calling operations execute locally in the browser under a strict Content Security Policy ("connect-src 'self'", "script-src 'self' 'unsafe-eval' 'wasm-unsafe-eval'", "worker-src 'self' blob:"), ensuring that no sequence data or analysis outputs are transmitted over the network. Browser execution and multi-sample workflows were verified on Google Chrome and Microsoft Edge configured with cross-origin isolation ("Cross-Origin-Opener-Policy: same-origin" and "Cross-Origin-Embedder-Policy: require-corp") to support "SharedArrayBuffer"-based multithreading and native Wasm Memory64 ("WASM64").

**Client-Side Wasm implementation of the CHO-MVC engine:** The browser-based CHO-MVC engine ("chomvc-owl.cpp") was compiled to Wasm using Emscripten ("emcc" v3.1.69) with "-O3" optimization, dynamic memory growth ("-s WASM=1 -s ALLOW_MEMORY_GROWTH=1"), an initial linear memory allocation of 3 GiB ("-s INITIAL_MEMORY=3221225472"), and a 4 GiB Wasm32 address-space ceiling ("-s MAXIMUM_MEMORY=4294967296"), replacing OpenMP multithreading with single-threaded execution stubs ("omp_get_max_threads() = 1"). To keep the browser user interface responsive during computation, the Wasm module executes inside a dedicated Web Worker ("chomvc_worker.js"), with Document Object Model (DOM) log and progress updates throttled to 100 ms intervals in the main UI controller ("chomvc-owl/app.js").

In MCHO-OWL, the CHO-MVC engine is tailored specifically for batch processing of uncompressed single-end FASTQ or FASTA inputs (".fastq" or ".fq"), whereas paired-end ("-p") and protein ("-P") modes are intentionally hidden in the web interface, to avoid excessive single-threaded runtime and browser tab freezes. Users can configure k-mer length (-k, range 15–32, default 20), read-scanning stride (-W, range 1–100, default 5), and optional variant calling ("-v"). Two reference workflows are supported:

1. **Reference loading and on-the-fly indexing:** Users may supply either a pre-built ".chk" flat binary index ("_wasm_load_index_stream", which unpacks "MatchInfo" records contiguously into "global_match_pool" and automatically infers the indexed k-mer length and sampling stride "w") or a raw FASTA reference (".fasta", ".fa", or ".fna"; "_wasm_load_fasta_stream", which constructs the flat hash index via lexicographical sorting of "(key, gene_id, pos)" tuples to preserve tie-breaking equivalence with the native CLI).
2. **Standalone index compilation and chunked export:** When building a ".chk" index for reuse ("Build Index"), the serialized binary structure is streamed out of Wasm linear memory in 4 MB chunks ("_wasm_prepare_index_export" and "_wasm_pump_index_chunk"), assembled into a JavaScript "Uint8Array" outside the 4 GiB Wasm address space, and transferred to the main thread via zero-copy "Transferable" buffers for local download.

For read mapping, each input FASTQ file is read sequentially using the browser "File.stream()" "ReadableStream" API in approximately 4 MB newline-aligned UTF-8 blocks (avoiding full-file buffering in browser RAM), copied into the Wasm heap, and processed by "_run_chomvc_wasm_chunk". Between samples in a batch, internal counters and depth arrays are reset ("_wasm_reset_quant_counters") while retaining the mounted reference index in Wasm memory. Per-sample counts and length-normalized TPM values ("_wasm_get_final_counts_tsv") are returned to the main thread and merged in JavaScript into multi-sample count (".count.txt") and TPM (".tpm.txt") matrices; when "-v" is enabled, filtered VCFv4.2 variant calls ("_wasm_get_final_vcf": DP >= 5.0, AF >= 0.05, and removal of dense SNP clusters exceeding two SNPs within 15 bp) are additionally exported ("*.vcf"). Following completion of index export or batch mapping, the UI enforces a page-reload guard to cleanly release the 3–4 GiB Wasm linear memory allocation before initiating a new analysis.

**Wasm Memory64 implementation of the kallisto engine:** To provide a complementary pseudoalignment-based workflow supporting paired-end reads and gzip-compressed inputs directly in the browser, the right panel of MCHO-OWL integrates a Wasm Memory64 port of "kallisto" v0.52.0 ("kallisto-web", release profile "v10.4-batch"). Using Emscripten "emcc" v3.1.69 ("build-wasm.sh"), "kallisto" was compiled ("MAX_KMER_SIZE=32", "USE_HDF5=OFF", "USE_BAM=OFF", without ASan/UBSan sanitizers) with native 64-bit Wasm addressing ("-sMEMORY64=1", "address: i64"), a 3 GiB memory ceiling ("-sMAXIMUM_MEMORY=3221225472"), 8 MiB main and pthread stack sizes ("-sSTACK_SIZE=8388608", "-sDEFAULT_PTHREAD_STACK_SIZE=8388608"), and POSIX thread support ("-pthread", "pthread_pool_size=9", supporting 1–8 user-selectable threads). For high-throughput execution, "-O3" optimization, selective link-time optimization ("-flto"), and Wasm SIMD128 ("-msimd128") were applied to quantification hot paths and vendored "zlib-ng" (built in generic Wasm, zlib-compatible mode without x86 intrinsics, configured with a 1 MiB gzip input buffer and 32 MiB or 16 MiB read batch buffers for 1–4 or 5–8 threads, respectively), while retaining serial index deserialization for stability.

Execution is coordinated by "KallistoRunner" ("kallisto-client.js") and a dedicated Web Worker ("kallisto-worker.js"). Prior to quantification, "preflightFastqFiles()" inspects the leading records of each selected FASTQ file (or ".fastq.gz" and ".fq.gz" files via the browser "DecompressionStream" API) in JavaScript to verify "@"/"+" record formatting and matching sequence and quality lengths. To process large FASTQ files and ".idx" indices without duplicating them into the JavaScript or Wasm heap, local "File"/"Blob" objects are mounted directly onto Emscripten's virtual filesystem via "WORKERFS" ("/reference/reference.idx" and per-sample "/read-mounts/sample_N" symlinked to "/reads"), using "Blob.slice()" ("freshBlobView") to reset "File" read handles across samples. A single instantiated WASM64 module ("noExitRuntime: true") is reused across all samples in a batch, unmounting sample read directories and clearing temporary output directories after each run. The interface supports both local "kallisto index" construction ("-k" odd integers 1–31, default 31; "-t" 1–8; optional "--make-unique") and pre-built ".idx" loading, as well as single-end ("--single" with configurable fragment length "-l", standard deviation (SD) "-s", and "--single-overhang") and paired-end (automatically paired by "*R1*"/"_1." and "*R2*"/"_2." filename patterns) batch quantification ("--plaintext", configurable bootstrap "-b", "--seed", and "--fr-stranded"/"--rf-stranded" options). Per-sample "abundance.tsv", "run_info.json", and Worker-timed "browser_performance.json" reports are generated, and "MatrixBuilder" ("batch-results.mjs") aggregates unrounded "est_counts" and "tpm" values across samples into downloadable "est_counts_matrix.tsv" and "tpm_matrix.tsv" matrices. To satisfy browser cross-origin isolation requirements for "SharedArrayBuffer"-backed Wasm multithreading and Memory64 execution, the web distribution includes both an Apache configuration (".htaccess") and a bundled Python HTTP server ("server.py") that set the "Cross-Origin-Opener-Policy: same-origin" and "Cross-Origin-Embedder-Policy: require-corp" response headers.

#### Implementation of GOATER-OWL

GOATER-OWL integrates a Wasm-compiled CHOMP ortholog identification engine ("chomp-owl.wasm") with a client-side statistical enrichment and visualization module implemented in native JavaScript ("index.html", "app.js", and "chomp_worker.js") (Tsugama, 2026c). Because the application relies solely on standard 32-bit Wasm (without requiring "WASM64" or "SharedArrayBuffer"-based cross-origin isolation), it is compatible with standard modern browsers and was verified on Google Chrome and Microsoft Edge. All sequence comparisons, statistical calculations, multiple-testing corrections, and vector plot generations execute locally on the client machine without transmitting sequence or expression data to external servers.

**Pre-built reference proteome indices and ontology dictionaries:** Six curated model-species reference datasets, *Homo sapiens*, *Mus musculus*, *Arabidopsis thaliana*, *Oryza sativa*, *Saccharomyces cerevisiae*, and *Escherichia coli*, were compiled and packaged with GOATER-OWL ("sequences_GO_PO_DO/"):

- **Reference proteomes:** Representative or reference proteome FASTA files were obtained from UniProt (UniProt Consortium, 2025) for *H. sapiens* ("UP000005640_9606"), *M. musculus* ("UP000000589_10090"), *S. cerevisiae* ("UP000002311_559292"), and *E. coli*

("UP000000625_83333"); from TAIR12 (Reiser et al., 2026) for *Arabidopsis* ("TAIR12_pep_20260922_representative_gene_model"); and from RAP-DB (Sakai et al., 2013) for *O. sativa* ("IRGSP-1.0_protein_2026-02-05").

- **Ontology associations:** Plant Gene Ontology (GO) and Plant Ontology (PO) annotations for *Arabidopsis* and *O. sativa* were retrieved from Zenodo (Cooper et al., 2026; "GO_Annotations_V6.zip" and "PO_Annotations_V6.zip"). Human and mouse GO and Disease Ontology (DO) gene association files (GAF) were retrieved from the Mouse Genome Informatics (MGI) Synteny Browser ("Human_GeneAssociation_GO_Synteny.gaf", "Human_GeneAssociation_DO_Synteny.gaf", "Mouse_GeneAssociation_GO_Synteny.gaf", and "Mouse_GeneAssociation_DO_Synteny.gaf") (Kolishovski et al., 2019) and mapped to UniProt accessions using "HUMAN_9606_idmapping.dat" and "MOUSE_10090_idmapping.dat". Yeast and *E. coli* GO annotations ("YEAST-uniprot.gaf" and "ECOLI-uniprot.gaf") were obtained from the Gene Ontology Consortium.
- **Catalog integration and binary index compilation:** Sequences and ontology terms were integrated per species ("_integrated.tsv"), filtered to retain proteins bearing at least one GO, PO, or DO term ("_w_terms.fa"), and compiled into compact ".chk" flat hash indices using CHO-MVC/CHOMP in protein mode with k-mer length 9 and sampling stride 3 ("chomvc -P -k 9 -w 3 -E <output.chk> <proteome.fa>").
- **Ontology term descriptions:** Standardized term names and definitions are resolved client-side from three Open Biomedical Ontologies (OBO) files hosted alongside the application: "go-basic.obo" (for GO, Gene Ontology Consortium, 2023), "HumanDO.obo" (for DO, Schriml et al., 2022), and "plant-ontology-21.obo" (for PO, Planteome Plant Ontology release #21, Cooper et al., 2024).

**Wasm CHOMP ortholog identification and ID transformation:** The CHOMP Wasm module ("chomp-owl.cpp") was compiled with Emscripten ("emcc" v3.1.69) using "-O3" optimization, dynamic memory growth ("-s WASM=1 -s ALLOW_MEMORY_GROWTH=1"), an initial heap of 3 GiB ("-s

INITIAL_MEMORY=3221225472"), and a 4 GiB ceiling ("-s MAXIMUM_MEMORY=4294967296"), and executes inside a dedicated Web Worker ("chomp_worker.js"). Selecting a reference species asynchronously fetches its pre-built ".chk" index ("_wasm_load_index_stream", configured for $k = 9$ and w = 3) and "_integrated.tsv" mapping catalog into memory. Query protein files (".fasta", ".fa", ".faa", ".fastq", or ".fq") are streamed sequentially via "File.stream()" in 4 MB raw "Uint8Array" blocks without intermediate UTF-8 decode/re-encode overhead, splitting multi-line protein FASTA inputs cleanly at "\n>" boundaries prior to calling "_run_chomvc_wasm_chunk". Within the Wasm core, multi-line sequences are concatenated while skipping whitespace and stop-codon asterisks and encoded into the 4-bit Murphy10 alphabet; users may select either high-sensitivity (-W 1) or high-speed (-W 2) query scanning strides. To avoid per-query dynamic hash-map allocations in single-threaded Wasm, offset histograms are accumulated in a pre-allocated flat scoreboard array ("flat_offset_scoreboard", spanning 4,000 offset slots per reference protein with a +2000 bias) and cleared sparsely via active-token tracking lists. For each query, the winning reference ortholog is selected by its primary offset peak (h1 >= 2), its top hit score is computed from the sum of primary and secondary peaks (h1 + h2), and query and reference coverage percentages are calculated using the effective sampling step (W * w). Formatted single-best-hit lines are accumulated in an internal C++ buffer ("JSProteinStream") and pumped out of Wasm linear memory in 4 MB chunks ("_wasm_prepare_protein_export" and "_wasm_pump_protein_chunk") via a streaming "TextDecoder", avoiding JavaScript string-concatenation limits and stack overflows while immediately freeing Wasm memory upon completion.

Returned top hits are filtered in JavaScript by user-defined minimum query coverage ("%", default "0%") and minimum hit count ("h1 + h2", default "2"), joined with the reference species' GO and PO/DO terms, and made available as a downloadable TSV matrix ("*_annotated_orthologs_matrix.tsv"). Furthermore, an interactive "Ortholog ID Transformation Controller" enables real-time editing of query identifiers—stripping or prepending/appending custom prefixes and suffixes and removing trailing isoform/version suffixes (".\d+")—and supports one-click injection of transformed IDs into the Mode 1 target list (described below) or of transformed ontology mappings (automatically partitioned into

"GO_Terms", "PO_Terms", "DO_Terms", and "Other_Terms" columns) into the Master DB background catalog (described below).

**Client-side enrichment analysis and vector visualization:** The enrichment engine operates on uploaded or pasted TSV, CSV, or TXT tables with user-configurable column indices and supports multiple term delimiters (",", ";", "|", and whitespace) across two analytical modes:

1. **Mode 1 (target list over-representation analysis):** Compares a discrete target gene or protein list against the Master DB background population using a one-sided upper-tail **Hypergeometric Test** (Fisher's exact principle) evaluated in log-factorial space, reporting fold enrichment as $(k / n) / (M / N)$.

2. **Mode 2 (continuous score distribution and rank analysis):** Evaluates continuous numerical matrices (e.g., $\log_2$ fold changes or Z-scores) using two non-parametric statistical methods: (i) a two-sided Mann–Whitney U distribution shift test (normal approximation with the median difference, Delta_Med, as effect size), and (ii) a DRIMust-like dynamic threshold rank test performing a bidirectional minimum hypergeometric (mHG)-style scan across both the top-ranked (high-score) and bottom-ranked (low-score) tails up to 95% of genes using an adaptive step size of max(1, floor(N / 200)), continuity-corrected hypergeometric z-scores, and Bonferroni-style adjustment across all scanned cutoffs in both tails.

Raw *p*-values across all tested terms are adjusted using the Benjamini–Hochberg (BH) (Benjamini and Hochberg 1995) step-down procedure to control the false discovery rate (FDR, default cutoff FDR-adjusted *p*-value of "0.05"). Results are rendered in a tabular view with color-coded "GO", "PO", and "DO" badges and interactive OBO definitions, plotted as an inline SVG horizontal bar chart of $-\log_{10}$(FDR-adjusted *p*-value) for up to the top 15 significant terms (colored blue for positive/enriched shifts and red for negative/bottom shifts), and exportable both as high-resolution (3x canvas-scaled) PNG figures and as full TSV reports ("goater_owl_enrichment_results.tsv").

#### Testing of CHO-MVC, CHO-MVG and CHOMP

**Hardware environment and datasets:** All CLI benchmarking tests were conducted on a workstation equipped with an AMD Ryzen 5 7640HS processor (6 cores / 12 threads), 25 GiB of allocated RAM, and an NVIDIA GeForce RTX 4090 GPU (24 GB VRAM), running Ubuntu 26.04.1 LTS on WSL2. For the RNA-seq read mapping, expression quantification, and variant-calling benchmarks of CHO-MVC, publicly available *Arabidopsis* paired-end RNA-seq datasets from (Yoon et al., 2024) (samples SQM21, SQM22, SQM23, SWT1, SWT2, and SWT3; National Center for Biotechnology Information Sequence Read Archive (NCBI SRA) accessions SRR22251989, SRR22251998, SRR22251997, SRR22251990, SRR22251991, and SRR22251992, respectively) were retrieved from the DDBJ Sequence Read Archive and extracted into paired FASTQ files using fasterq-dump (--split-files). The *Arabidopsis* TAIR10 cDNA reference transcriptome (Arabidopsis_thaliana.TAIR10.cdna.all.fa) and gene annotation (Arabidopsis_thaliana.TAIR10.63.gff3) were downloaded from Ensembl Plants (release 63) (Yates et al., 2026). In addition, publicly available paired-end RNA-seq datasets for pearl millet (*Cenchrus americanus*, also known as *Pennisetum glaucum*) (Ji et al., 2021; samples CK_R96h_1–3 and D_R96h_1–3; SRA accessions SRR16071968–SRR16071973) were retrieved from the DDBJ Sequence Read Archive (https://www.ddbj.nig.ac.jp/dra/index-e.html) alongside their respective reference transcriptomes and protein sequences from TGIF-DB (Varshney et al., 2017; Tsugama and Takano, 2021) to evaluate the end-to-end browser-based workflows of MCHO-OWL, DEAR-OWL (Kambara et al., 2026), MEAM-OWL (Jin et al., 2026) and GOATER-OWL.

For protein homology benchmarking of CHOMP, reference proteome datasets were obtained for *Arabidopsis* ("Arabidopsis_thaliana.TAIR10.pep.all.fa", Ensembl Plants release 63), rice (*Oryza sativa*) ("all.pep", MSU/RGAP version 7.0 (Hamilton et al., 2025)), and pearl millet ("Pg_protein_seqs.fa", TGIF-DB).

**CHO-MVC parameter sweeps and scalability evaluation:** To evaluate the impact of indexing stride, read-scanning stride, and multithreading on CHO-MVC runtime and output consistency, systematic parameter sweeps were executed on the *Arabidopsis* single-end read files using pre-built .chk indices (-L), 10 threads (-t 10), and variant calling enabled (-v):

1. **Index sampling stride (-w) sweep:** The indexing stride was varied across w = 1, 2, 4, 6, 8, 10, 14, 18, 22, 26, and 30 for each k-mer length k = 15, 20, 25, and 30, with the read scanning stride fixed at W = 1.
2. **Read scanning stride (-W) sweep:** The read scanning stride was varied across W = 1, 2, 4, 6, 8, 10, 14, 18, 22, 26, and 30 for k = 15, 20, 25, and 30 with w = 1, as well as for k = 15 and 20 with w = 2.
3. **Thread scalability (-t) sweep:** OpenMP thread counts were tested across t = 1, 2, 4, 6, 8, 10, 15, 20, 25, 30, 40, 50, 60, 80, 100, and 120 using fixed sequence parameters (-k 20, -w 1, and -W 1).

Wall-clock execution times were measured via system timestamps ("date +%s") and analyzed alongside compressed input FASTQ file sizes (*.fq.gz). To evaluate mapping sensitivity and expression quantification concordance across the *k*-mer length (-k), indexing stride (-w), and read-scanning stride (-W) parameter sweeps, outputs were aggregated across quality-controlled samples (excluding sample SWT1_2 due to low sequencing quality) using custom Python scripts. Mapping rates were calculated as the percentage of total input FASTQ reads assigned by CHO-MVC. Gene-level expression estimates (raw read counts and TPM values) were log2(x + 1)-transformed and compared against reference estimates from STAR (Dobin et al., 2013) and kallisto using both Pearson linear correlation (*r*) and Spearman rank correlation (*rho*) coefficients, with the inter-tool correlation between STAR and Kallisto serving as the reference baseline. Across all parameter combinations, summary metrics (mapping rate, wall-clock execution time, and Pearson correlation against Kallisto TPM) were evaluated as the mean and standard deviation across samples.

**Comparison of CHO-MVC and CHO-MVG with Kallisto and STAR:** CHO-MVC (-W 1 and -W 5 settings) and GPU-accelerated CHO-MVG (executed on the NVIDIA GeForce RTX 4090 GPU using run_chomvg_pipeline.sh) were benchmarked against Kallisto (v0.48.0) and STAR (v2.7.11b) using the *Arabidopsis* TAIR10 cDNA reference transcriptome (Arabidopsis_thaliana.TAIR10.cdna.all.fa) and 10 CPU threads (-t 10). For CHO-MVC and CHO-MVG, benchmarks were structured into eight distinct execution regimes covering both paired-end (-p) and single-end reads, with (-v) and without variant calling, under default *k*-mer and stride parameters (-k 20 -w 1 with on-the-fly index construction):

- **Batch mode:** All samples listed in the manifest (manifest_pe.txt or manifest_se.txt) were processed in a single invocation with one-time index construction (Batch_VCF_PE, Batch_VCF_SE, Batch_CountOnly_PE, and Batch_CountOnly_SE).
- **Per-sample loop mode:** Each sample was executed individually with per-run index construction to record both per-sample runtimes and cumulative wall-clock times (Loop_VCF_PE, Loop_VCF_SE, Loop_CountOnly_PE, and Loop_CountOnly_SE).

The CountOnly regimes (omitting -v) provided direct quantification-only comparisons against Kallisto, whereas the VCF regimes (-v) enabled end-to-end mapping, quantification, and variant-calling comparisons against the STAR pipeline:

- **Kallisto:** The reference index was generated using "kallisto index", and per-sample expression quantification was performed using "kallisto quant -t 10" for paired-end reads and "kallisto quant -t 10 --single -l 200 -s 20" for single-end reads.
- **STAR:** The reference index was generated using "STAR --runThreadN 10 --runMode genomeGenerate --genomeSAindexNbases 10 --genomeSAsparseD 3 --genomeChrBinNbits 14 --limitGenomeGenerateRAM 31000000000". Read alignment was executed with "STAR --runThreadN 10 --readFilesCommand zcat --outSAMtype BAM Unsorted --genomeSAsparseD 3 --genomeChrBinNbits 14 --limitGenomeGenerateRAM 24000000000 --limitBAMsortRAM 24000000000", followed by coordinate sorting and indexing via "samtools sort -@ 10 -m 1500M" and "samtools index -@ 10". Gene-level read counts were quantified against a TAIR10 SAF annotation file using "featureCounts -T 10 -F SAF" (with "-p" added for paired-end reads). Variant calling on the sorted BAM alignments was performed using "minipileup -f", and the resulting calls were filtered via a custom Python script (filter_star_vcf.py) to retain non-reference variant sites with read depth DP >= 5 and indel lengths <= 100 bp, matching the filtering thresholds of CHO-MVC.

Index construction time, per-sample and cumulative wall-clock runtimes ("date +%s"), runtime scaling with compressed input FASTQ file size, and gene-level expression concordance were compared across tools (plot_benchmarks_complete.py and plot_benchmarks_filesize-time.py). For variant-calling benchmarks, VCFs produced by CHO-MVC (-W 1 and -W 5, in both paired-end and single-end modes across samples SQM21, SQM22, SQM23, SWT2, and SWT3) were evaluated against filtered STAR-derived variant sets using a custom Python script (eval_variant_pair.py). Variants were categorized into SNPs, insertions, and deletions, and inter-tool concordance was defined as matching variant categories on the same transcript at the exact coordinate (0 bp tolerance) for SNPs or within a ±5 bp positional tolerance for indels. In addition, recovery of the known 2-bp deletion in *VIP1* ("AT1G43700.1", 1-based position 540) present in the *VIP1 POSF21 bZIP29 bZIP30* quadruple mutant (Lapham et al., 2018; Yoon et al., 2024) (QM2 mutant corresponding to the SQM21, SQM22 and SQM23 RNA-seq samples, with SWT2 and SWT3 serving as wild-type controls) was assessed by querying deletion calls within a ±10-bp window around position 540. To examine differences in indel call profiles between CHO-MVC and STAR, pooled and per-sample indel size distributions from the "-W 1" CHO-MVC and filtered STAR + minipileup VCFs were profiled for both paired-end and single-end datasets with a Python script ("plot_indel_size_dist.py").

**Comparison of CHOMP with DIAMOND:** For protein sequence homology search benchmarking, CHOMP (-P) was evaluated against DIAMOND (v2.1.14) across four plant proteome query-database pairs, comprising pearl millet (retrieved from TGIF-DB) and garden asparagus (*Asparagus officinalis*, retrieved from TGIF-DB (Harkess et al., 2017; Tsugama and Takano, 2021)) query proteomes searched against rice (*Oryza sativa*, retrieved from the MSU Rice Genome Annotation Project) and *Arabidopsis* (TAIR10, retrieved from Ensembl Plants release 63) reference proteomes (PM vs. Rice, PM vs. Ath, Asp vs. Rice, and Asp vs. Ath). CHOMP was benchmarked using 10 threads (-t 10) across a parameter grid of k-mer lengths ($k = 5–12$), indexing strides ($w = 1$, 2, and 3), and query-scanning strides ($W = 1$, 2, and 3). DIAMOND was executed using 10 threads (--threads 10), an E-value threshold of 1e-5 (--evalue 1e-5), and a maximum of five target hits per query (--max-target-seqs 5) to match CHOMP's top-five output format, under both its default "fast" mode and "--mid-sensitive" mode. Wall-clock index/database construction times and query search times were recorded at sub-second resolution using "date +%s.%N". To quantify search accuracy ("chomp_match_rate.py" and "chomp_plot.py"),

#### References


Benjamini Y, Hochberg Y. Controlling the false discovery rate: a practical and powerful approach to multiple testing. J R Stat Soc B. 1995; 57:2 89-300.

Bray NL, Pimentel H, Melsted P, Pachter L. Near-optimal probabilistic RNA-seq quantification. Nat Biotechnol. 2016; 34: 525-527. https://doi.org/10.1038/nbt.3519

Cooper L, Elser J, Jaiswal P, LaPorte MA. Planteome Knowledgebase Version 6.0 Release January 2026. Zenodo. 2026. https://doi.org/10.5281/zenodo.18637006, 13 February 2026, dataset repository.

Cooper L, Elser J, Laporte MA, Arnaud E, Jaiswal P. Planteome 2024 update: reference ontologies and knowledgebase for plant biology. Nucleic Acids Res. 2024; 52: D1548-D1555. https://doi.org/10.1093/nar/gkad1028

Danecek P, Auton A, Abecasis G, Albers CA, Banks E, DePristo MA, Handsaker RE, Lunter G, Marth GT, Sherry ST, McVean G, Durbin R; 1000 Genomes Project Analysis Group. The variant call format and VCFtools. Bioinformatics. 2011; 27: 2156-2158. https://doi.org/10.1093/bioinformatics/btr330

Dobin A, Davis CA, Schlesinger F, Drenkow J, Zaleski C, Jha S, Batut P, Chaisson M, Gingeras TR. STAR: ultrafast universal RNA-seq aligner. Bioinformatics. 2013; 29: 15-21. https://doi.org/10.1093/bioinformatics/bts635

Gene Ontology Consortium; Aleksander SA, Balhoff J, Carbon S, Cherry JM, Drabkin HJ, Ebert D, Feuermann M, Gaudet P, Harris NL, Hill DP, Lee R, Mi H, Moxon S, Mungall CJ, Muruganugan A, Mushayahama T, Sternberg PW, Thomas PD, Van Auken K, Ramsey J, Siegele DA, Chisholm RL, Fey P, Aspromonte MC, Nugnes MV, Quaglia F, Tosatto S, Giglio M, Nadendla S, Antonazzo G, Attrill H, Dos Santos G, Marygold S, Strelets V, Tabone CJ, Thurmond J, Zhou P, Ahmed SH, Asanitthong P, Luna Buitrago D, Erdol MN, Gage MC, Ali Kadhum M, Li KYC, Long M, Michalak A, Pesala A, Pritazahra A, Saverimuttu SCC, Su R, Thurlow KE, Lovering RC, Logie C, Oliferenko S, Blake J,

Christie K, Corbani L, Dolan ME, Drabkin HJ, Hill DP, Ni L, Sitnikov D, Smith C, Cuzick A, Seager J, Cooper L, Elser J, Jaiswal P, Gupta P, Jaiswal P, Naithani S, Lera-Ramirez M, Rutherford K, Wood V, De Pons JL, Dwinell MR, Hayman GT, Kaldunski ML, Kwitek AE, Laulederkind SJF, Tutaj MA, Vedi M, Wang SJ, D'Eustachio P, Aimo L, Axelsen K, Bridge A, Hyka-Nouspikel N, Morgat A, Aleksander SA, Cherry JM, Engel SR, Karra K, Miyasato SR, Nash RS, Skrzypek MS, Weng S, Wong ED, Bakker E, Berardini TZ, Reiser L, Auchincloss A, Axelsen K, Argoud-Puy G, Blatter MC, Boutet E, Breuza L, Bridge A, Casals-Casas C, Coudert E, Estreicher A, Livia Famiglietti M, Feuermann M, Gos A, Gruaz-Gumowski N, Hulo C, Hyka-Nouspikel N, Jungo F, Le Mercier P, Lieberherr D, Masson P, Morgat A, Pedruzzi I, Pourcel L, Poux S, Rivoire C, Sundaram S, Bateman A, Bowler-Barnett E, Bye-A-Jee H, Denny P, Ignatchenko A, Ishtiaq R, Lock A, Lussi Y, Magrane M, Martin MJ, Orchard S, Raposo P, Speretta E, Tyagi N, Warner K, Zaru R, Diehl AD, Lee R, Chan J, Diamantakis S, Raciti D, Zarowiecki M, Fisher M, James-Zorn C, Ponferrada V, Zorn A, Ramachandran S, Ruzicka L, Westerfield M. The Gene Ontology knowledgebase in 2023. Genetics. 2023; 224: iyad031. https://doi.org/10.1093/genetics/iyad031

Hamilton JP, Li C, Buell CR. The rice genome annotation project: an updated database for mining the rice genome. Nucleic Acids Res. 2025; 53: D1614-D1622. https://doi.org/10.1093/nar/gkae1061

Harkess A, Zhou J, Xu C, Bowers JE, Van der Hulst R, Ayyampalayam S, Mercati F, Riccardi P, McKain MR, Kakrana A, Tang H, Ray J, Groenendijk J, Arikit S, Mathioni SM, Nakano M, Shan H, Telgmann-Rauber A, Kanno A, Yue Z, Chen H, Li W, Chen Y, Xu X, Zhang Y, Luo S, Chen H, Gao J, Mao Z, Pires JC, Luo M, Kudrna D, Wing RA, Meyers BC, Yi K, Kong H, Lavrijsen P, Sunseri F, Falavigna A, Ye Y, Leebens-Mack JH, Chen G. The asparagus genome sheds light on the origin and evolution of a young Y chromosome. Nat Commun. 2017; 8: 1279. https://doi.org/10.1038/s41467-017-01064-8

Kolishovski G, Lamoureux A, Hale P, Richardson JE, Recla JM, Adesanya O, Simons A, Kunde-Ramamoorthy G, Bult CJ. The JAX Synteny Browser for mouse-human comparative genomics. Mamm Genome. 2019; 30: 353-361. https://doi.org/10.1007/s00335-019-09821-4

Lapham R, Lee LY, Tsugama D, Lee S, Mengiste T, Gelvin SB. *VIP1* and its homologs are not required for *Agrobacterium*-mediated transformation, but play a role in *Botrytis* and salt stress responses. Front Plant Sci. 2018; 9: 749. https://doi.org/10.3389/fpls.2018.00749

Murphy LR, Wallqvist A, Levy RM. Simplified amino acid alphabets for protein fold recognition and implications for folding. Protein Eng. 2000; 13: 149-152. https://doi.org/10.1093/protein/13.3.149

Rossberg A (ed.). WebAssembly Core Specification. W3C. 2019. https://www.w3.org/TR/wasm-core-1/ (11 December 2026, date last accessed).

Reiser L, Proia A, Bakker E, Subramaniam S, Khosa K, Sawant S, Chen X, Prithvi T, Berardini TZ. Recent major changes to TAIR: updates to the database, website, and *Arabidopsis* genome. Genetics. 2026; 232: iyaf248. https://doi.org/10.1093/genetics/iyaf248

Sakai H, Lee SS, Tanaka T, Numa H, Kim J, Kawahara Y, Wakimoto H, Yang CC, Iwamoto M, Abe T, Yamada Y, Muto A, Inokuchi H, Ikemura T, Matsumoto T, Sasaki T, Itoh T. Rice Annotation Project Database (RAP-DB): an integrative and interactive database for rice genomics. Plant Cell Physiol. 2013; 54: e6. https://doi.org/10.1093/pcp/pcs183

Schriml LM, Munro JB, Schor M, Olley D, McCracken C, Felix V, Baron JA, Jackson R, Bello SM, Bearer C, Lichenstein R, Bisordi K, Dialo NC, Giglio M, Greene C. The Human Disease Ontology 2022 update. Nucleic Acids Res. 2022; 50: D1255-D1261. https://doi.org/10.1093/nar/gkab1063

Tsugama D. CHUMA (v1.0.1). Zenodo. 2026a. https://doi.org/10.5281/zenodo.25077702, 11 December 2026, software repository.

Tsugama D. MCHO-OWL (v1.0.0). Zenodo. 2026b. https://doi.org/10.5281/zenodo.25078048, 11 December 2026, software repository.

Tsugama D. GOATER-OWL (v1.0.0). Zenodo. 2026c. https://doi.org/10.5281/zenodo.25078127, 11 December 2026, software repository.

Tsugama D, Takano T. TGIF-DB: terse genomics interface for developing botany. BMC Res Notes. 2021; 14: 181. https://doi.org/10.1186/s13104-021-05599-4

UniProt Consortium. UniProt: the Universal Protein Knowledgebase in 2025. Nucleic Acids Res. 2025; 53: D609-D617. https://doi.org/10.1093/nar/gkae1010

Varshney RK, Shi C, Thudi M, Mariac C, Wallace J, Qi P, Zhang H, Zhao Y, Wang X, Rathore A, Srivastava RK, Chitikineni A, Fan G, Bajaj P, Punnuri S, Gupta SK, Wang H, Jiang Y, Couderc M, Katta MAVSK, Paudel DR, Mungra KD, Chen W, Harris-Shultz KR, Garg V, Desai N, Doddamani D, Kane NA, Conner JA, Ghatak A, Chaturvedi P, Subramaniam S, Yadav OP, Berthouly-Salazar C, Hamidou F, Wang J, Liang X, Clotault J, Upadhyaya HD, Cubry P, Rhoné B, Gueye MC, Sunkar R, Dupuy C, Sparvoli F, Cheng S, Mahala RS, Singh B, Yadav RS, Lyons E, Datta SK, Hash CT, Devos KM, Buckler E, Bennetzen JL, Paterson AH, Ozias-Akins P, Grando S, Wang J, Mohapatra T, Weckwerth W, Reif JC, Liu X, Vigouroux Y, Xu X. Pearl millet genome sequence provides a resource to improve agronomic traits in arid environments. Nat Biotechnol. 2017; 35: 969-976. https://doi.org/10.1038/nbt.3943

Yates AD, Austine-Orimoloye O, Azov AG, Barba M, Barnes I, Barrera-Enriquez VP, Becker A, Bennett R, Berry A, Bhai J, Bhurji SK, Branco Lins PR, Brooks L, Budhanuru Ramaraju S, Campbell LI, Carbajo Martinez M, Carpenter J, Charkhchi M, Cortes LA, Davidson C, Dickson S, Dodiya K, Donaldson S, El Houdaigui B, El Naboulsi T, Fairbrother-Browne A, Falola O, Fatima R, Gonzalez Martinez J, Gurbich T, Hall H, Hardy M, Hollis Z, Hunt T, Kay M, Kaikala V, Lazar A, Lemos D, Lodha D, Mathlouthi N, Merino GA, Merritt R, Mirabueno LP, Mushtaq A, Nakib Hossain S, Pérez-Silva JG, Piližota I, Poppleton D, Prosovetskaia I, Raj S, Salam AIA, Saraf S, Sinha S, Sipos B, Sitnik V, Suner MM, Surapaneni L, Tierney JAS, Urbina-Gómez D, Veidenberg A, Walsh TA, Allen JM, Alvarez-Jarreta J, Cheema J, Batista da Rocha J, De Silva NH, Tricomi FF, Giorgetti S, Ilsley GR, Keatley J, Loveland JE, Mudge JM, Naamati G, Tate J, Willhoft NL, Winterbottom A, Flint BR, Frankish A, Haggerty L, Hunt SE, Clark EL, Dyer SC, Freeberg MA, Martin FJ, Finn RD. Ensembl 2026. Nucleic Acids Res. 2026; 54: D1053-D1060. https://doi.org/10.1093/nar/gkaf1239

Yoon HS, Fujino K, Liu S, Takano T, Tsugama D. VIP1 and its close homologs confer mechanical stress tolerance in *Arabidopsis* leaves. Plant Physiol Biochem. 2024; 215: 109021. https://doi.org/10.1016/j.plaphy.2024.109021

### Supplementary Figures

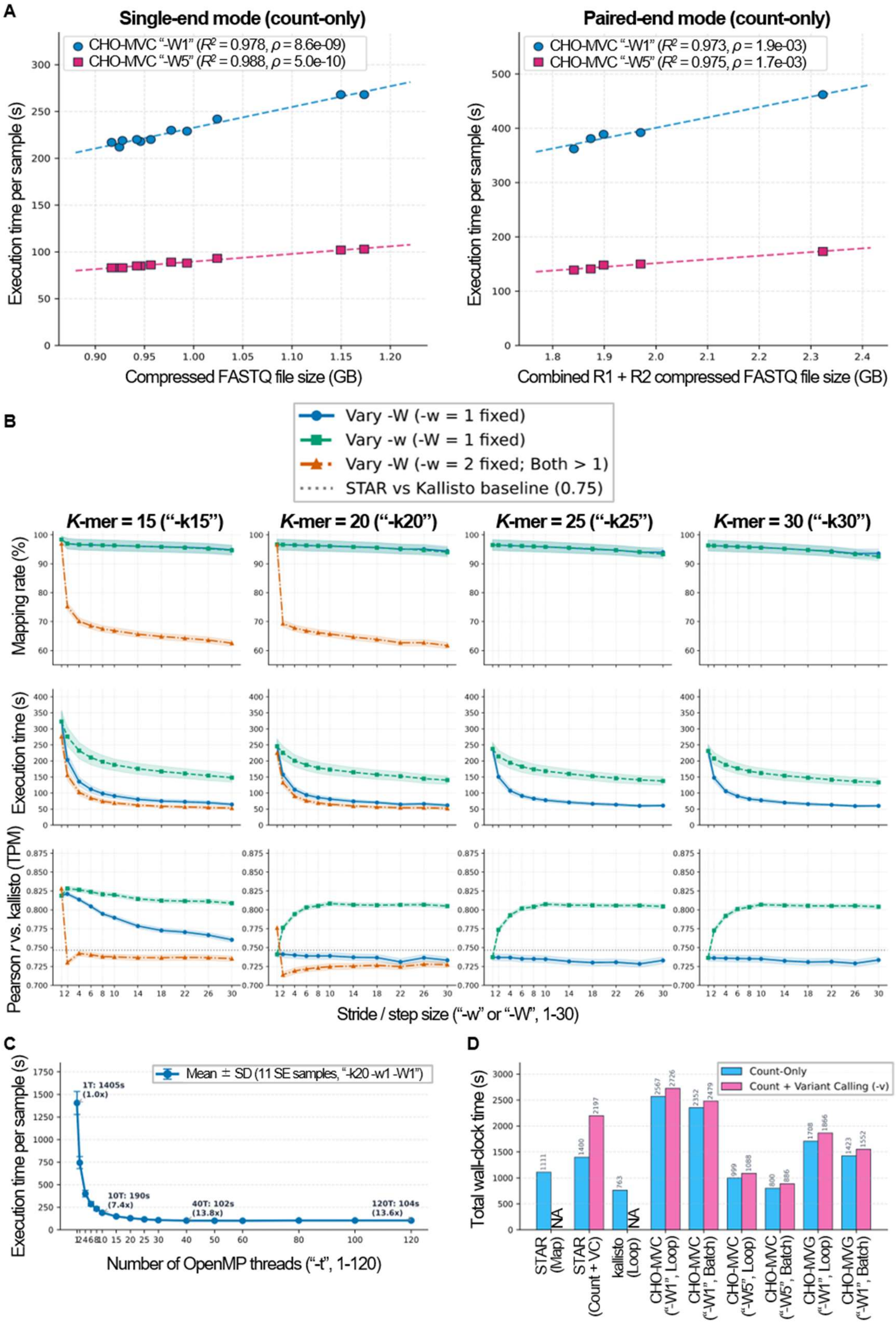

**Supplementary Figure S1. Benchmarking CHO-MVC (CLI version).**

**(A)** Effects of read data size on CHO-MVC execution time. Analysis was conducted across 11 Arabidopsis single-end RNA-seq samples with “-W1” and “-W5” options (without variant calling), using pre-built ".chk" indices from all Arabidopsis cDNA sequences (left panel), and across five paired-end samples with “-p” (for paired-end) as well as the above options.

**(B)** Effects of $k$-mer length ("-k"), indexing stride ("-w"), and read-scanning stride ("-W"). Parameter sweeps were conducted across 11 Arabidopsis single-end RNA-seq samples ("-t 10 -v", using pre-built ".chk" indices from all cDNA sequences). Curves and shaded bands correspond to means and SD, respectively, across samples for percentage of input reads mapped (top panels), wall-clock execution time per sample (seconds) (middle) and Pearson correlation coefficient ($r$) of "log2(TPM + 1)" expression estimates between CHO-MVC and kallisto (bottom). The correlation baseline between STAR and kallisto (gray dotted line) is presented as a control.

**(C)** Effects of the thread number (“-t”) for OpenMP. Analysis was conducted using the indicated options and the above 11 single-end (SE) samples.

**(D)** Effects of the batch mode (“Batch”), which load the indices only once for multiple samples, and GPU utilization (“CHO-MVG”). The above 11 SE samples were analyzed with the indicated options and tools. For “Loop”, indices were loaded for each sample (i.e., 11 times in total). NA: not applicable.

**A**

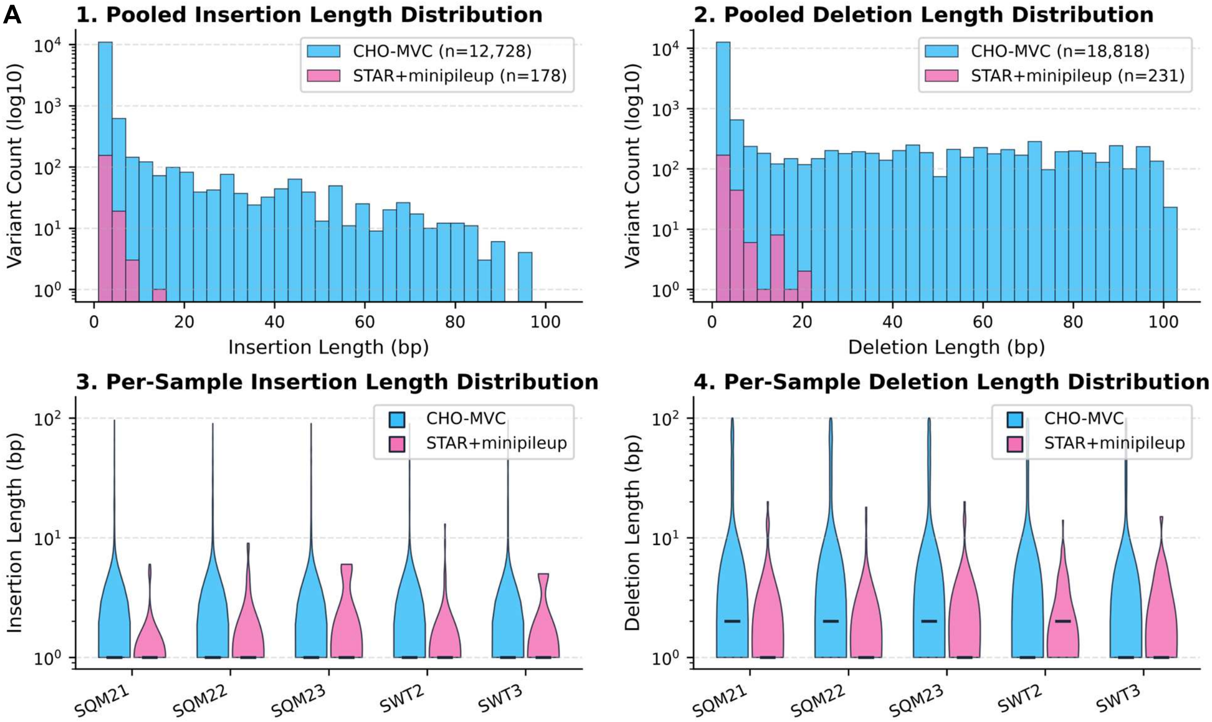


1. Pooled Insertion Length Distribution
Variant Count (log10)
$10^4$
$10^3$
$10^2$
$10^1$
$10^0$
CHO-MVC (n=12,728)
STAR+minipileup (n=178)
0 20 40 60 80 100
Insertion Length (bp)
2. Pooled Deletion Length Distribution
Variant Count (log10)
$10^4$
$10^3$
$10^2$
$10^1$
$10^0$
CHO-MVC (n=18,818)
STAR+minipileup (n=231)
0 20 40 60 80 100
Deletion Length (bp)
3. Per-Sample Insertion Length Distribution
Insertion Length (bp)
$10^2$
$10^1$
$10^0$
CHO-MVC
STAR+minipileup
SQM21 SQM22 SQM23 SWT2 SWT3
4. Per-Sample Deletion Length Distribution
Deletion Length (bp)
$10^2$
$10^1$
$10^0$
CHO-MVC
STAR+minipileup
SQM21 SQM22 SQM23 SWT2 SWT3


**B**

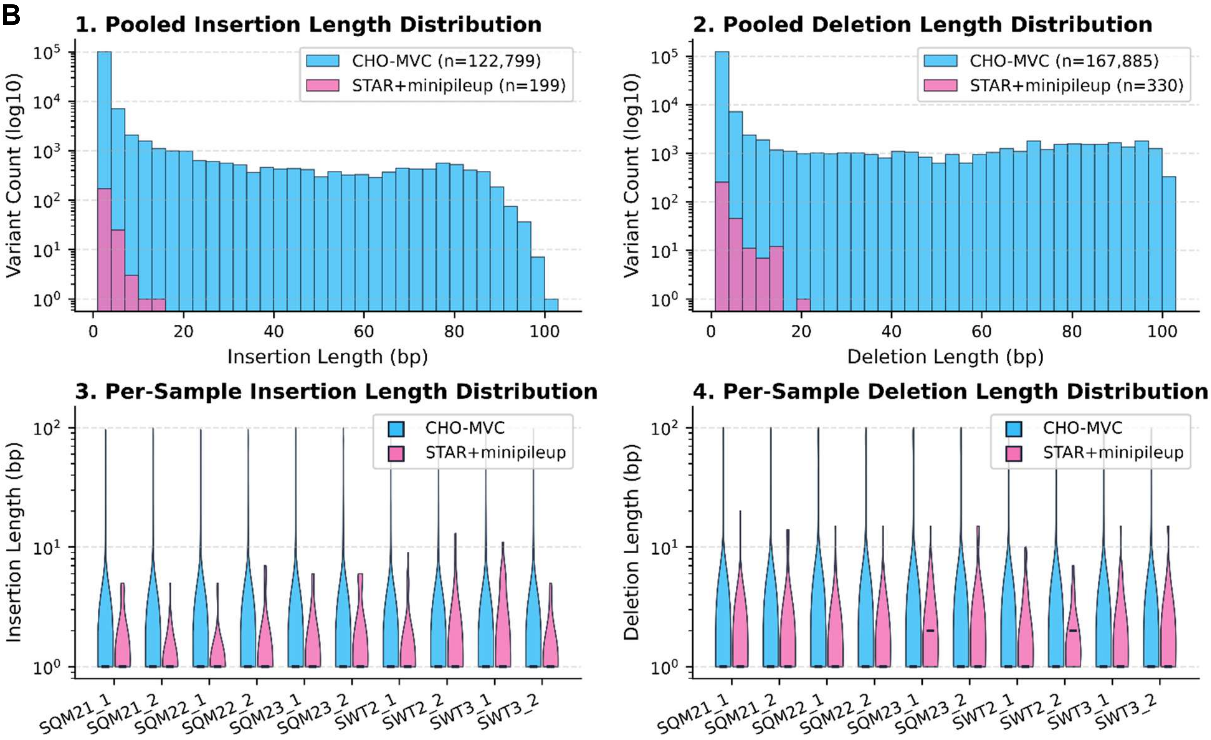


1. Pooled Insertion Length Distribution
Variant Count (log10)
$10^5$
$10^4$
$10^3$
$10^2$
$10^1$
$10^0$
CHO-MVC (n=122,799)
STAR+minipileup (n=199)
0 20 40 60 80 100
Insertion Length (bp)
2. Pooled Deletion Length Distribution
Variant Count (log10)
$10^5$
$10^4$
$10^3$
$10^2$
$10^1$
$10^0$
CHO-MVC (n=167,885)
STAR+minipileup (n=330)
0 20 40 60 80 100
Deletion Length (bp)
3. Per-Sample Insertion Length Distribution
Insertion Length (bp)
$10^2$
$10^1$
$10^0$
CHO-MVC
STAR+minipileup
SQM21_1 SQM21_2 SQM22_1 SQM22_2 SQM23_1 SQM23_2 SWT2_1 SWT2_2 SWT3_1 SWT3_2
4. Per-Sample Deletion Length Distribution
Deletion Length (bp)
$10^2$
$10^1$
$10^0$
CHO-MVC
STAR+minipileup
SQM21_1 SQM21_2 SQM22_1 SQM22_2 SQM23_1 SQM23_2 SWT2_1 SWT2_2 SWT3_1 SWT3_2

**Supplementary Figure S2. Indel length distributions of CHO-MVC ("-W1") and STAR + minipileup variant calls.**

**(A)** Variants called from paired-end *Arabidopsis* RNA-seq dataset (n = 5 samples). Pooled length histograms (log10 variant counts) are presented for insertions (n = 12,728 vs. 178, panel 1) and deletions (n = 18,818 vs. 231, panel 2). Per-sample violin plots indicate distributions of insertion length (panel 3) and deletions length (panel 4). Black horizontal bars denote sample medians.

**(B)** Variants called from single-end *Arabidopsis* RNA-seq dataset (n = 10 samples, unpaired samples from the above five samples). For the panel 1, n = 122,799 vs. 199; for the panel 2, n = 167,885 vs. 330.

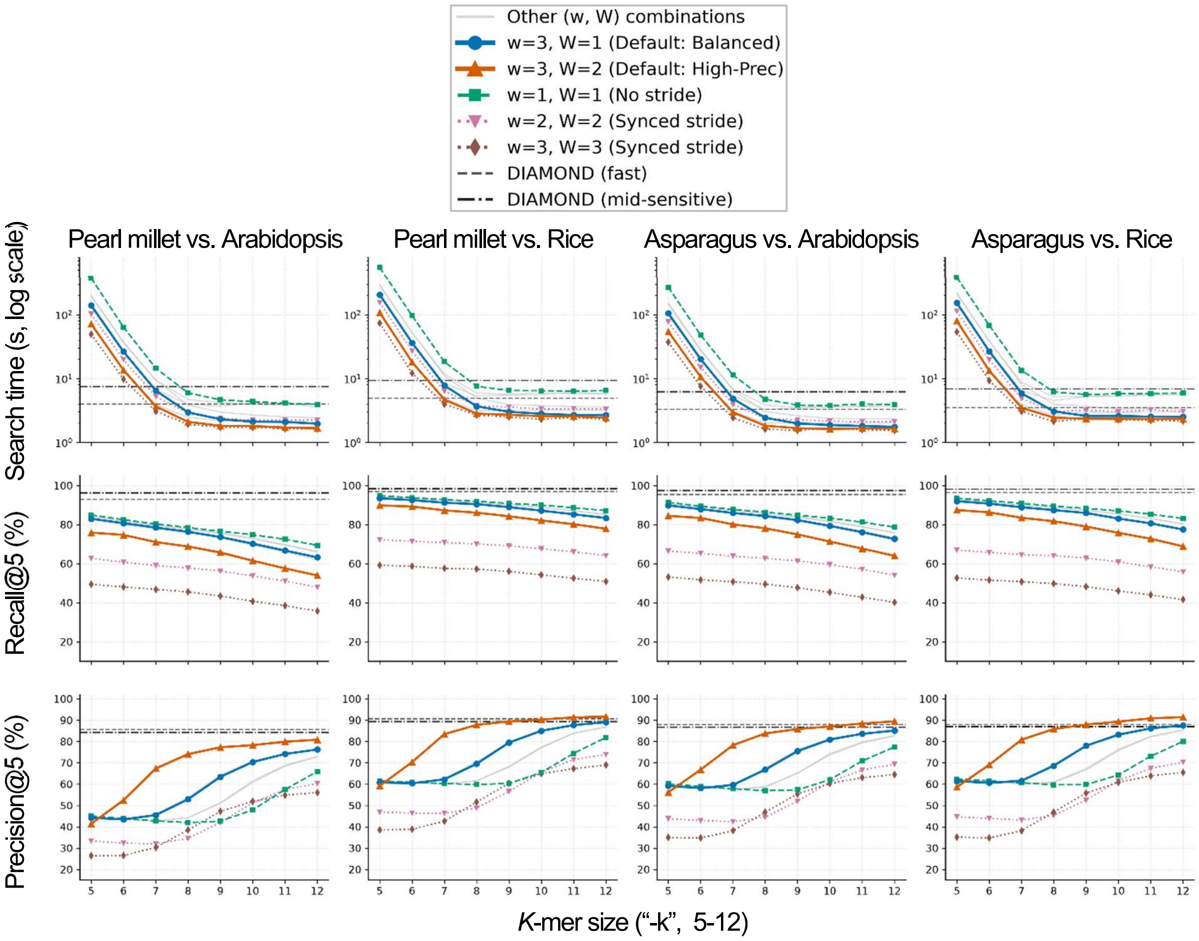


**Supplementary Figure S3. Benchmarking of CHOMP (CLI version) against DIAMOND across four plant proteome query-database pairs.** Pearl millet and garden asparagus (“Asparagus”) proteomes were searched against *Arabidopsis* and rice reference proteomes using CHOMP ("-P", "-t 10") across *k*-mer lengths ("k”, 5-12) and combinations of indexing stride ("-w") and query-scanning stride ("-W"), and compared against DIAMOND (with the option "--threads 10 --evalue 1e-5 --max-target-seqs 5") in "fast" (black dashed line) and "mid-sensitive" (black dash-dotted line) modes. Recall@5 (%): percentage of query sequences for which precomputed BLASTP top-1 hits (from TGIF-DB) were identified by CHOMP or DIAMOND analysis, against all query sequences; Precision@5 (%): percentage of query sequences for which precomputed BLASTP top-1 hits (from TGIF-DB) were identical to CHOMP or DIAMOND top-1 hits, against the query sequences that possessed any CHOMP or DIAMOND hits.

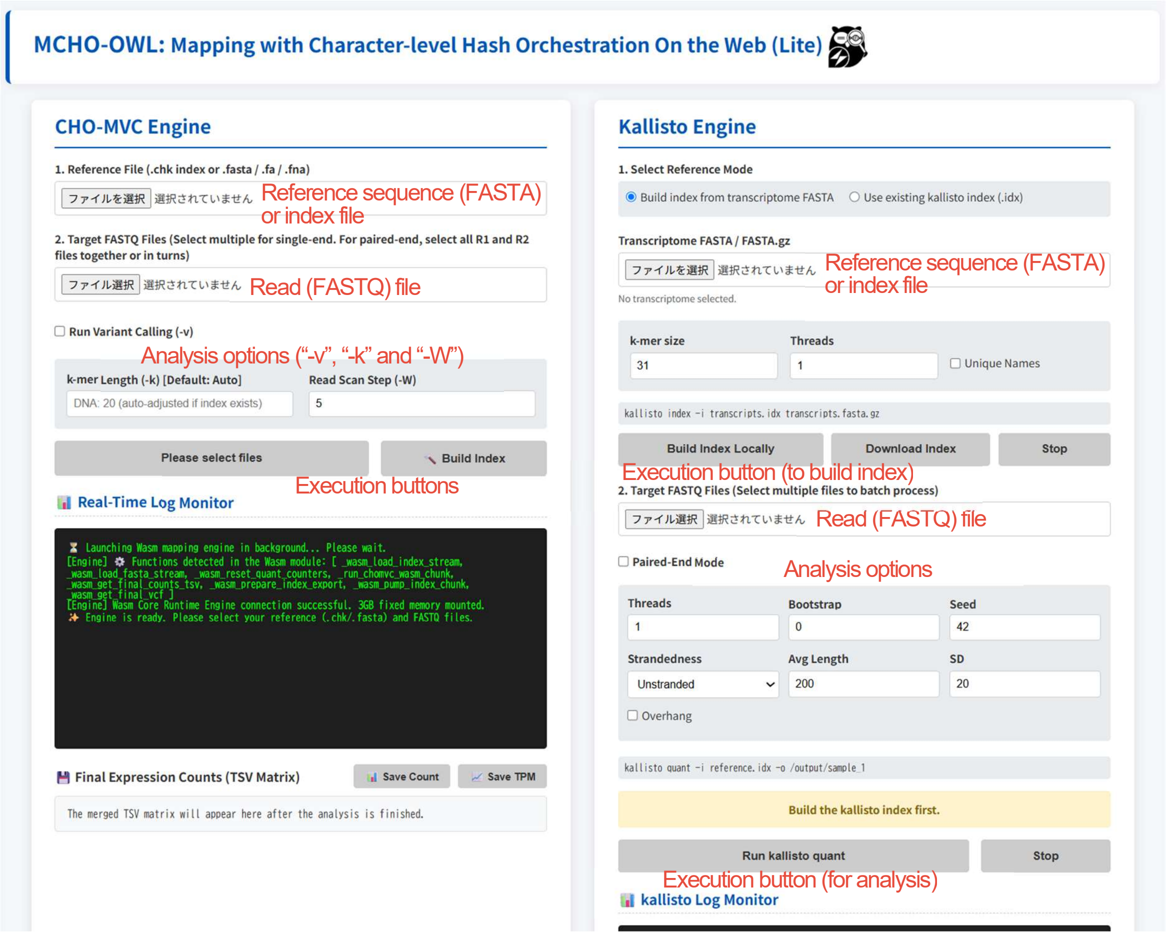


**Supplementary Figure S4. The user interface of MCHO-OWL.** Major input fields, analysis options, and execution controls are indicated.

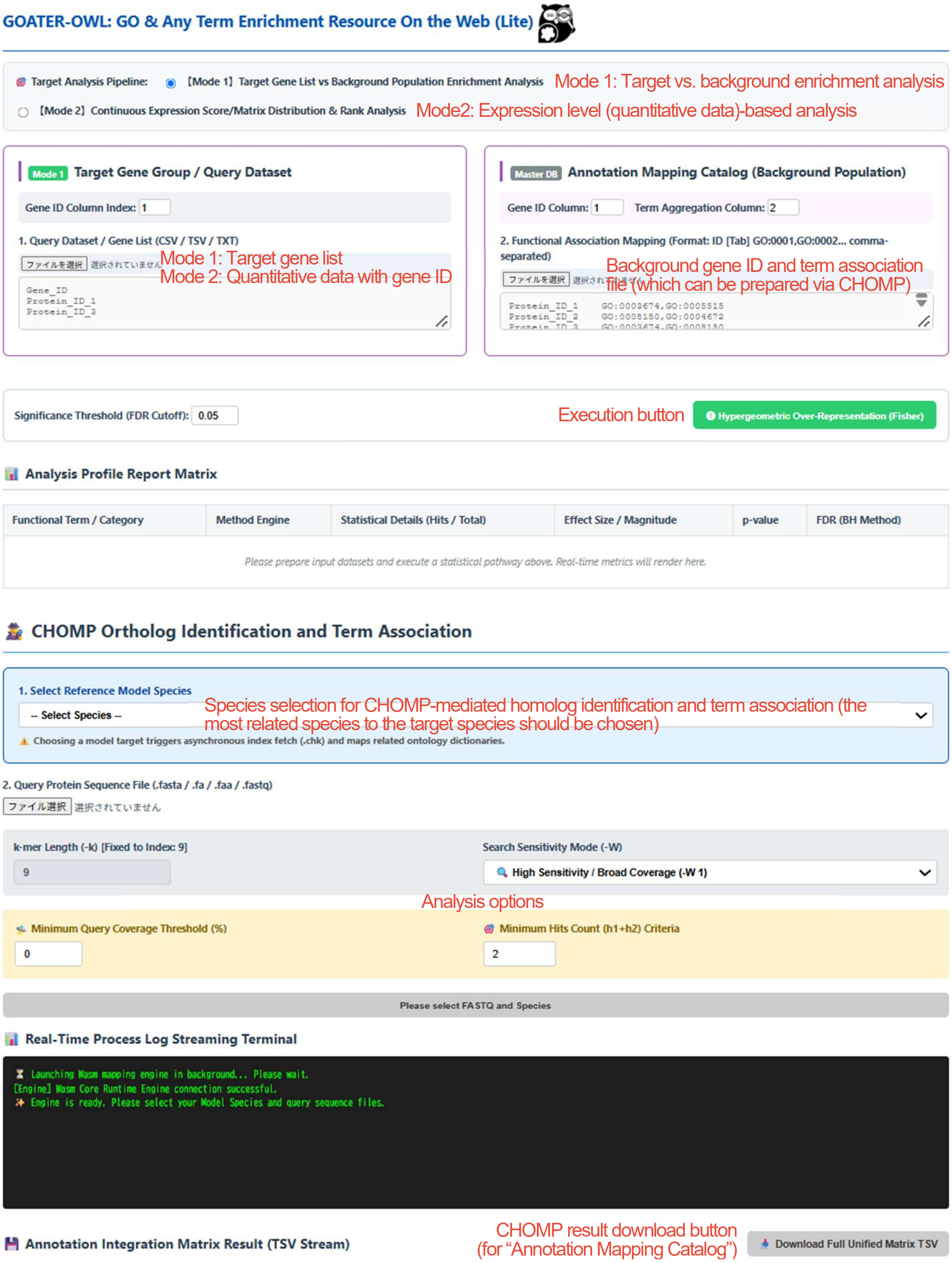


**Supplementary Figure S5. The user interface of GOATER-OWL.** Major input fields, CHOMP-based annotation options, and enrichment-analysis controls are indicated.
